# Protein language models and early sampling reveal lineage-specific gene families in mayfly gill regeneration

**DOI:** 10.64898/2026.12.09.772648

**Authors:** Patricia Medina-Burgos, Carlos Martín-Blanco, Israel Barrios-Núñez, Ildefonso Cases, Fernando Casares, Ana M. Rojas

## Abstract

*Cloeon dipterum*, a mayfly with high regenerative capacity, provides a non-model system for investigating appendage regeneration in insects. Its gills, involved in respiration and osmoregulation, regenerate within days of amputation. Here, we investigate transcriptional changes during gill regeneration, from the wound response to full recovery. Because only 40% of the 16,287 *C. dipterum* genes had Gene Ontology annotation from *D. melanogaster* orthologs, we first expanded the proteome annotation: homology-based transfer raised coverage to 68%, and protein language model (ProtT5) predictions extended it to nearly all genes. Combined with temporal RNA-seq data, these annotations revealed a progression from an extensive early response involving immunity, signaling and tissue remodeling toward programmes associated with DNA replication, structural reorganization and recovery. It also identified Yellow/MRJP-like proteins and a mayfly-specific lineage of Methuselah-like G protein-coupled receptors with significant differential temporal regulation during early regeneration, illustrating how protein language models aid discovery in poorly characterized organisms.

## Introduction

Regeneration, the ability to restore damaged or lost tissues and organs, is widespread but unevenly distributed across animals and often involves the reactivation of developmental pathways, some shared across distantly related species [1–4]. Because regeneration has been studied at the molecular level in only a small fraction of the species capable of it, distinguishing conserved mechanisms from lineage- or tissue-specific adaptations requires a wider diversity of animals.

Several insects can restore damaged or lost appendages [4–8], and the mayfly *Cloeon dipterum* (*C. dipterum*) has recently emerged as a model for regeneration [9]. Mayflies (Ephemeroptera) are an ancient insect lineage whose aquatic nymphs bear abdominal gills for respiration and osmoregulation; *C. dipterum* nymphs regenerate experimentally removed gills within approximately 7-9 days [9, 10], an accessible system for studying organ restoration.

A previous transcriptomic study of gill regeneration in *C. dipterum* [10] associated DNA replication, mitosis, chromatin regulation, protein synthesis and proteostasis, including the neddylation pathway, with regeneration and showed that homologs of some differentially expressed genes are required for wing regeneration in *Drosophila melanogaster* (*D. melanogaster*) [10]. Two aspects nevertheless remained unexplored. First, whole gills were plucked, so the earliest responses to injury, wound healing and the initiation of regeneration occurred before the regenerating gill became visible and were not sampled. Second, functional interpretation relied on annotation transferred from *D. melanogaster* orthologs, identified, for example, with OrthoFinder [11]; as in many non-model organisms, a substantial fraction of the *C. dipterum* proteome lacked such annotation, limiting the interpretation of its transcriptional response [12].

Protein language models (pLMs) can annotate poorly characterised proteins by capturing relationships beyond detectable sequence similarity [12, 13]. Combined with homology-based annotation, they can extend the interpretation of transcriptomic data from non-model organisms and draw attention to genes otherwise overlooked for lack of annotation.

Here, we address both limitations. We sampled regenerating and contralateral control gills during wound healing, active regeneration and morphological recovery, and expanded the functional annotation of the *C. dipterum* proteome by integrating homology-based approaches with ProtT5-derived predictions. These annotations associate the regeneration response with immunity, signalling, tissue remodelling, DNA replication and cellular maintenance. Examining the genes behind the ProtT5 predictions, together with a family-level analysis of the time-dependent contrasts, identified gene families whose members are regulated differently over time in regenerating gills, among them Yellow/MRJP-like proteins and a mayfly-specific lineage of Methuselah-like G protein-coupled receptors. Combining transcriptomics with protein language model-based annotation can thus extend the interpretation of regeneration in non-model organisms and identify candidate protein families for functional study.

## Results

### 1 Rapid wound healing precedes a slower regenerative phase and elicits a strong early transcriptional response

#### 1.1. Experimental characterisation of gill regeneration

Gills, flat epithelial paddles traversed by tracheae, are the main respiratory and osmoregulatory organs of *C. dipterum* nymphs (Fig. 1F) and regenerate fully after amputation [10]. To access the earliest response to damage, we removed approximately the distal half of the gills of 21-day-old nymphs, using the contralateral, unoperated gills as controls (Fig. 1); in total, about 4,000 gills were dissected (Supplementary Data 1 (Table 1.1)).

**Figure 1.**
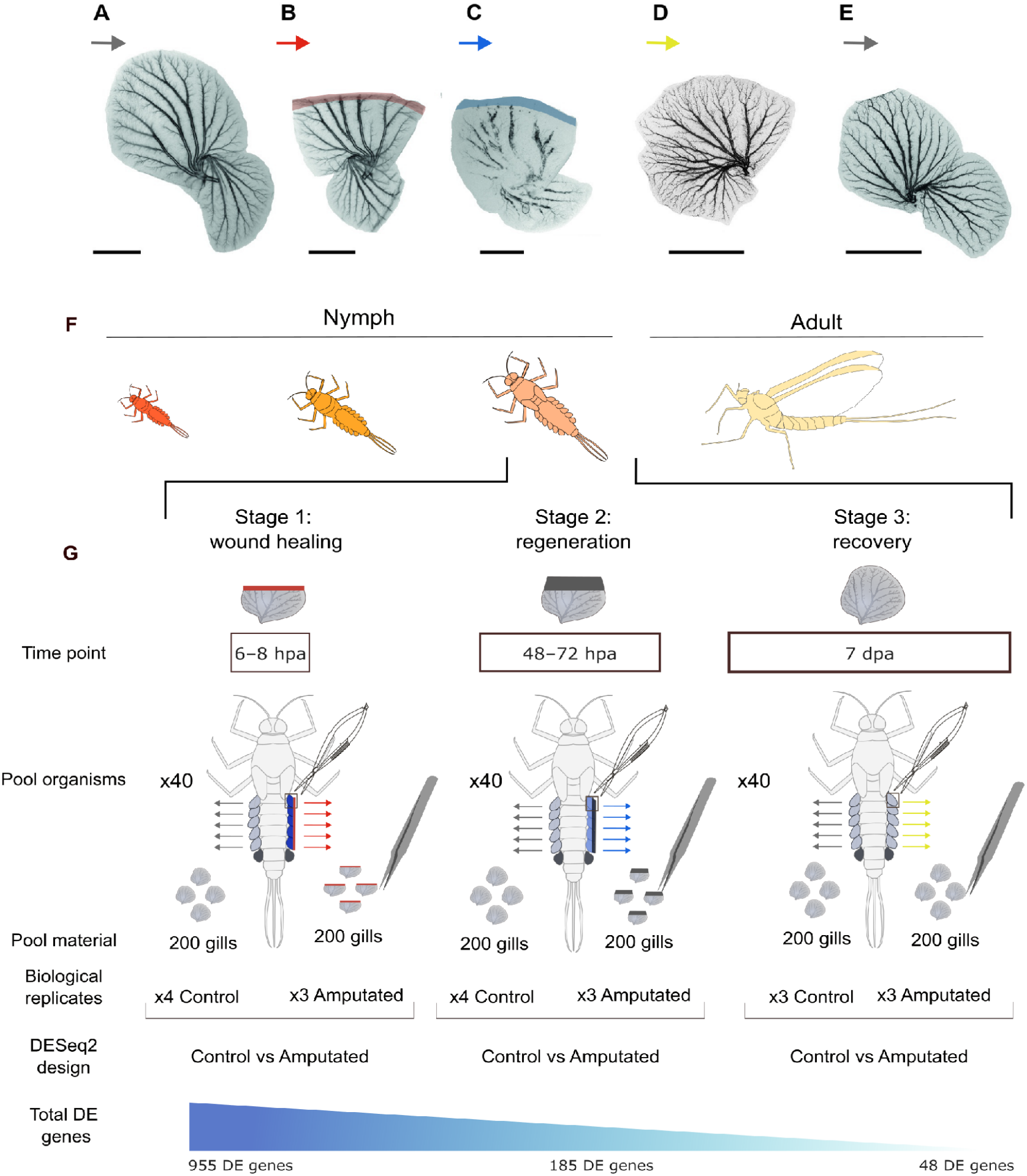
Experimental design and gill regeneration stages in *Cloeon dipterum*. **A** Contralateral control gill at stage 1 (6 hours post-amputation, hpa); grey arrows in **G** indicate the untreated gills of one side of the abdomen, used as controls for the amputated gills of the opposite side. **B** Amputated gill at stage 1 (6 hpa); the scar formed after amputation at mid-gill level is coloured red. Red arrows indicate the first organism shown in the pooled sample in **G**. **C** Amputated gill at stage 2 (48-72 hpa), at scar detachment during the second molt; the distal rim, cleared of tracheae, probably represents a regenerating blastema (blue). Blue arrows indicate the second organism in **G**. **D** Amputated gill at stage 3 (7 days post-amputation, dpa), which has regained its original size relative to the contralateral control; yellow arrows indicate the third organism in **G. E** Contralateral control gill at 7 dpa (grey arrows). F Larval development: from embryo to the final larval instar, nymphs keep their overall structure and grow through successive molts; gills are present throughout aquatic larval development but lost in adults. **G** Experimental design. Stage 1 (6 hpa): gills amputated medially and dissected when the melanized scar is visible; stage 2 (48-72 hpa): gills dissected after molting, scar detachment and early regeneration; stage 3 (7 dpa): gills almost fully regenerated. Each pool comprised ∼200 amputated or contralateral control gills from ∼40 nymphs (from several mothers, fed algae and chard), with at least three replicates per stage; differentially expressed (DE) genes, up- and down-regulated, were identified with DESeq2 (regenerating vs control gills). Scale bars: 100 µm (A-C), 500 µm (**D, E**).

**Table 1.** Expansion of gene-level Gene Ontology annotation coverage by the homology annotation set in *Cloeon dipterum*. Counts are distinct genes with at least one GO term in the indicated aspect, out of 16,287 genes. Additional genes are those present in the HO aggregate but absent from the UniProt *D. melanogaster* ortholog-based annotation in that aspect. A gene can occur in multiple aspects, so rows cannot be summed. These values measure gene coverage, not GO-term counts or annotation accuracy.

| **GO category** | **UniProt *D. melanogaster* ortholog-based annotation** | **HO (Homology) total** | **annotated genes added by HO** |
|---|---|---|---|
| Any aspect | 6443 (39.56%) | 11128 (68.32%) | 4685 |
| BP | 5780 (35.49%) | 9394 (57.68%) | 3614 |
| MF | 5240 (32.17%) | 9271 (56.92%) | 4031 |
| CC | 5988 (36.77%) | 9948 (61.08%) | 3960 |

We sampled three stages corresponding to distinct morphological phases: stage 1 (wound healing, 6-8 hours post-amputation, hpa), with rapid wound sealing and a melanised strip along the amputation line (Fig. 1A,B); stage 2 (regeneration, 48-72 hpa), after molting and loss of the melanized scar, when tracheae have retracted from the distal margin and a translucent blastema-like region is apparent (Fig. 1C); and stage 3 (recovery, 7 days post-amputation, dpa), when the gills have largely regained their size, tracheation and differentiation (Fig. 1D,E), as described previously [9, 14].

#### 1.2 Stage-specific analyses reveal a strong early transcriptional response

Regenerating gills differed from their contralateral controls in 955 genes at stage 1, 185 at stage 2 and 48 at stage 3 (Fig. 1G; Supplementary Data 1 (Table 1.2a)): the largest transcriptional differences occurred immediately after amputation and decreased as regeneration proceeded.

#### 1.3 Across-stage analyses reveal changes in transcriptional dynamics during regeneration

Because stage-specific comparisons do not describe how expression changes between stages, we also analysed the two successive transitions (stage 1 to 2 and stage 2 to 3).

Within regenerating gills, 2,398 genes changed expression between stages 1 and 2 and 2,065 between stages 2 and 3 (adjusted p < 0.05). About one-third of these changes (733 and 683 genes) also occurred, almost always in the same direction, in control gills, so these temporal sets include systemic changes probably associated with the intervening molt rather than with regeneration.

We then tested directly whether temporal changes differed between regenerating and control gills. The condition-by-stage interaction analyses identified 219 genes during the early transition and 5 during the later transition (adjusted p < 0.05).

Both analyses detected more genes during the early transition, indicating an acute early response to amputation; nearly all interaction genes were also in the temporal sets (210 of 219 and 5 of 5).

### 2 Expanding the functional coverage of the Cloeon *dipterum* proteome

As in many non-model organisms, a substantial fraction of the *C. dipterum* proteome lacks functional annotation (Fig. 2A). We therefore expanded it with homology-based (HO) approaches and evaluated protein language models (pLMs) and other deep-learning predictors. We used the *C. dipterum* UniProt reference proteome [15] (UP000494165; release 2024_01), which comprises 16,287 genes encoding 30,339 proteins.

**Figure 2.**
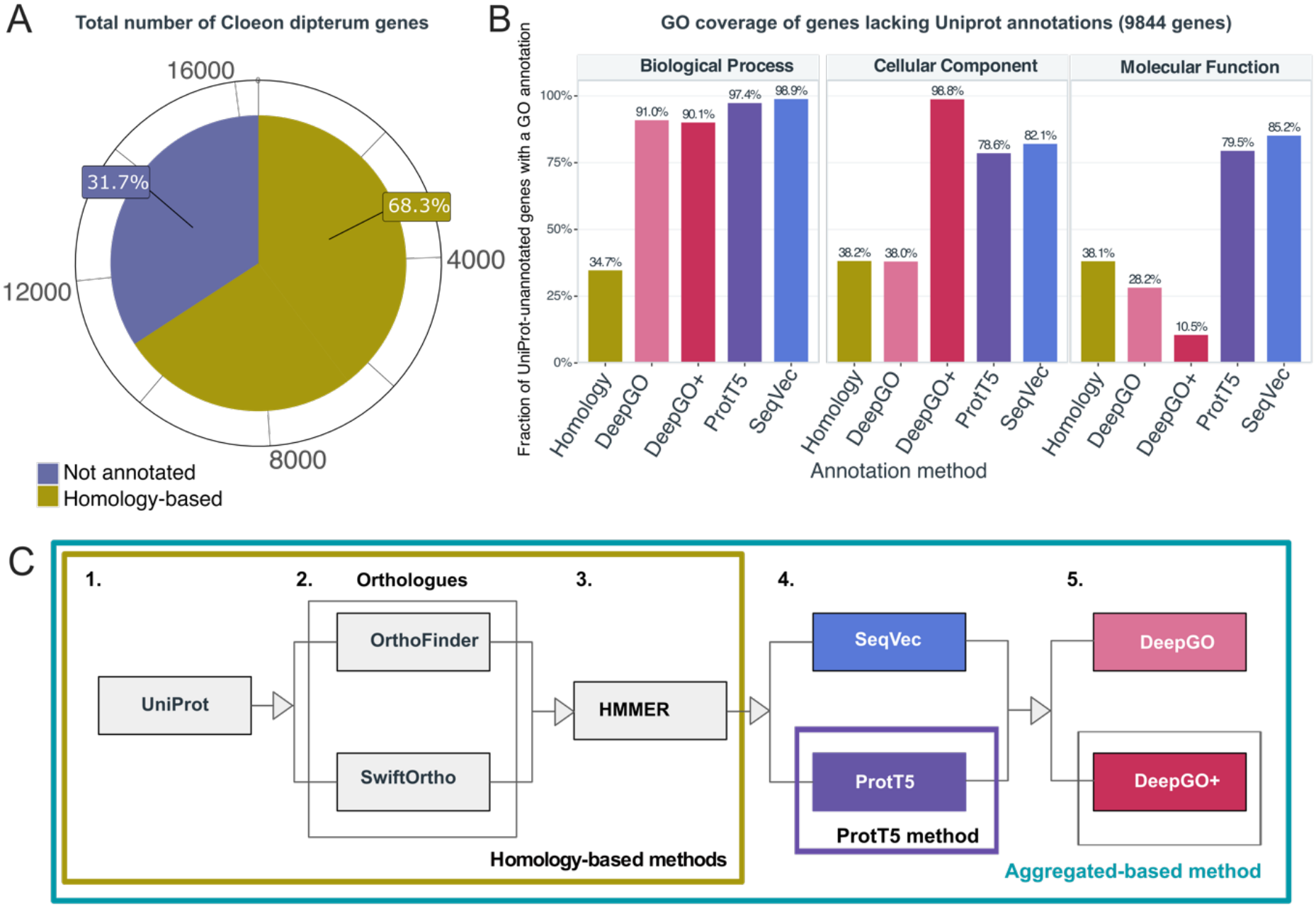
*C. dipterum* proteome annotation status and annotation workflow. **A** Of the 16,287 reference genes, 6,443 (39.6%) had at least one UniProt *D. melanogaster* ortholog-based annotation (GO terms transferred from *D. melanogaster* reciprocal-best-hit orthologs). The homology-based aggregate covered 11,128 genes (68.3%), adding 4,685 genes beyond that mapping and leaving 5,159 (31.7%) without a homology-based GO annotation. **B** Coverage among the 9,844 genes lacking a UniProt *D. melanogaster* ortholog-based annotation in any GO aspect. For BP, CC, and MF, each bar shows the fraction of these same 9,844 genes with at least one annotation from the homology-based aggregate, DeepGO, DeepGO+, ProtT5, or SeqVec. Methods may annotate the same gene, so bar heights should not be summed. **C** Flowchart depicting our aggregation (AGG) protocol to annotate the “dark proteome” of *C. dipterum*. We selected first annotations coming from homology sequences (yellow box) and completed unannotated sequences with pLMs (purple box), followed by DL.

#### 2.1. Homology-based (HO) approaches extend the UniProt *Drosophila melanogaster* ortholog-based annotation

Of these genes, 6,443 (39.6%) had at least one Gene Ontology (GO) [16, 17] annotation (Supplementary Data 2): the GO terms of *D. melanogaster* UniProt entries transferred to their *C. dipterum* reciprocal-best-hit orthologs (hereafter, the Dme-orth annotation (Methods)), covering 5,780 genes for Biological Process (BP), 5,240 for Molecular Function (MF) and 5,988 for Cellular Component (CC) (Table 1). UniProt’s own electronic annotation of the *C. dipterum* proteins covered 9,934 genes in July 2023, when the predictions were made; genes first annotated after that date provided an independent test of the predictions (see below).

We expanded gene-level coverage through homology-based (HO) annotation transfer using OrthoFinder [11] and SwiftOrtho [18], together with protein-domain inference using HMMER [19]. The HO annotation set used for subsequent GO analyses covered 11,128 genes (68.3% of the 16,287-gene set), including 4,685 genes without an annotation in the Dme-orth. Coverage reached 9,394 genes for BP , 9,271 genes for MF , and 9,948 genes for CC (Table 1).

#### 2.2. Protein language models increase annotation coverage in *Cloeon dipterum*’s proteome

To extend annotation beyond HO approaches, we evaluated two pLM-based predictors, ProtT5 and SeqVec, alongside the deep-learning predictors DeepGO and DeepGO+ (Fig. 2; Supplementary Data 1 (Table 1.3a)). Among the 9,844 genes without a Dme-orth, the HO mapping provided BP terms for 34.7% and MF terms for 38.1%, whereas ProtT5 provided predictions for 97.4% and 79.5%, respectively (Fig. 2B); coverage of the other predictors depended on the GO aspect (for example, DeepGO+ covered 98.8% in CC but 10.5% in MF).

We compared each method’s predictions with the electronic GO annotations that UniProt had assigned to *C. dipterum* proteins in July 2023, classifying predictions as exact, close (direct parent or child), related (same branch) or unrelated (Supplementary Fig. 1; Supplementary Note 1). The HO transfer was agreed upon best with these annotations but covered fewer genes. For BP, most predictions of the pLMs and of the other deep-learning predictors fell outside the branch of the reference term, whereas for MF and CC ProtT5 reached branch-level agreement comparable to or higher than that of the other predictors; ProtT5 and SeqVec also produced the most specific terms (highest information content). Against GO terms that UniProt assigned only after the predictions were made, ProtT5 had predicted the exact term for 22%, 28% and 41% of genes (BP, MF and CC) and a term in the same branch for 35%, 51% and 61%, compared with 2%, 5% and 22% (exact term) when the predictions were shuffled among genes; SeqVec performed slightly below ProtT5, and DeepGO and DeepGO+ close to the shuffled expectation (Supplementary Data 1 (Table 1.4)). Because the UniProt annotations are themselves electronic, these comparisons measure concordance with them rather than accuracy.

#### 2.3 Integration of different approaches for functional annotation to prioritize evolutionary-based information

We therefore combined the sources hierarchically, separately for BP, MF and CC: HO annotations first, then pLM-based predictions and, finally, the other deep-learning predictors for genes still unannotated (Fig. 2C). The resulting integrated annotation (AGG) was used for the GO enrichment analyses of regeneration-associated genes.

#### 2.4 Contribution of the Prot-trans model to *C. dipterum* proteome annotation

ProtT5 was favoured in previous benchmarking in model organisms [12] and selected on that basis by a subsequent large-scale animal-proteome study [13]; here it assigned at least one GO term to 16,278 of the 16,287 genes, compared with 11,128 for the HO mapping.

To isolate the contribution of ProtT5 after HO annotation, we compared BP assignments in the 9,844 genes lacking a Dme-orth annotation (Fig. 3). The HO mapping assigned a BP term to 3,414 of them (34.7%; Fig. 2B,3A); adding ProtT5 only where a gene lacked BP terms raised coverage to 9,621 genes (97.7%; Fig. 2B,3B) and the number of distinct directly assigned BP terms from 1,462 to 4,105. Of the representative terms displayed, 13 first appear after ProtT5 is added (Supplementary Data 3).

**Figure 3.**
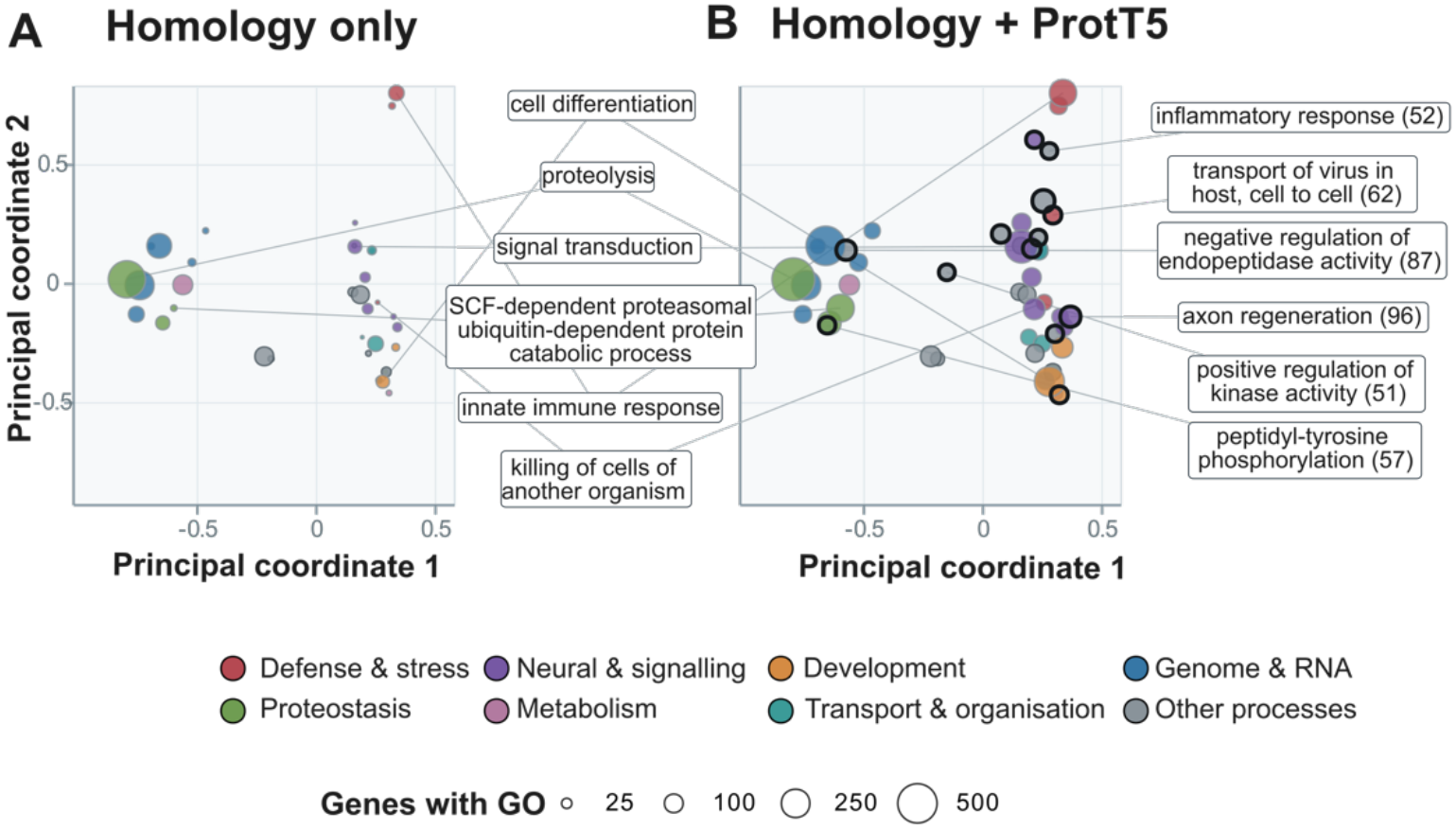
Biological process annotations contributed by homology aggregation and ProtT5. Both panels show the same 9,844 *C. dipterum* genes without a GO annotation in the UniProt *D. melanogaster* ortholog-based annotation across BP, MF, and CC. Among them, 4,685 received a homology-based GO annotation in at least one aspect, including 3,414 with a BP annotation; 5,159 had no homology-based GO annotation in any aspect. **A** Direct BP terms from the homology-based mapping (3,414 genes with BP). **B** The same homology assignments plus original ProtT5 BP predictions only for genes lacking homology BP terms (9,621 genes with BP). Bubbles represent 48 BP GO terms selected from semantic-similarity groups using both panels. Area indicates the number of distinct genes directly assigned the exact term on a common scale; an absent bubble means zero direct assignments. Direct assignments are the most specific terms of each gene, after removal of redundant parent terms (is_a/part_of relations only). The first two principal coordinates of Wang semantic distance set identical positions in both panels; axes have no direct biological units. Colors indicate wide display themes, each grouping several GO terms (for example, Proteostasis: proteolysis, protein ubiquitination, proteasome assembly and SCF-dependent proteasomal ubiquitin-dependent protein catabolic process); the theme of every term is given in Supplementary Data 3. Black outlines identify the 13 terms with direct assignments only in B; other borders distinguish bubbles from the background. Six B-only terms selected for discussion are labelled to the right of panel B, and shared examples are labelled between the panels; all 13 B-only terms are named in Supplementary Data 3. The HO-then-ProtT5 *C. dipterum* OrgDb supplied GO metadata for semantic calculations, whereas bubble counts came directly from the source mappings. The plot summarizes computational annotation frequency and term similarity, not statistical enrichment or experimental validation. All 48 representative GO terms and panel counts are provided in the Figure 3 source data (Supplementary Data 3).

Six of the 13 terms that first appear with ProtT5 are labelled in Fig. 3B, among them axon regeneration, negative regulation of endopeptidase activity and positive regulation of kinase activity (Supplementary Note 1). Thus, ProtT5 supplies BP hypotheses for most genes without a homology-based BP assignment; this integrated annotation was used in all subsequent RNA-seq analyses.

### 3 Exploring the functional coverage of the *Cloeon dipterum* gill regeneration transcriptomes

#### 3.1 Expanded functional coverage of regeneration-associated genes

We next evaluated the contribution of each annotation approach to the functional characterization of differentially expressed (DE) genes identified in the stage-specific and across-stage transcriptomic analyses (Fig. 4, Table 2, Supplementary Data 1 (Table 1.2c)).

**Figure 4.**
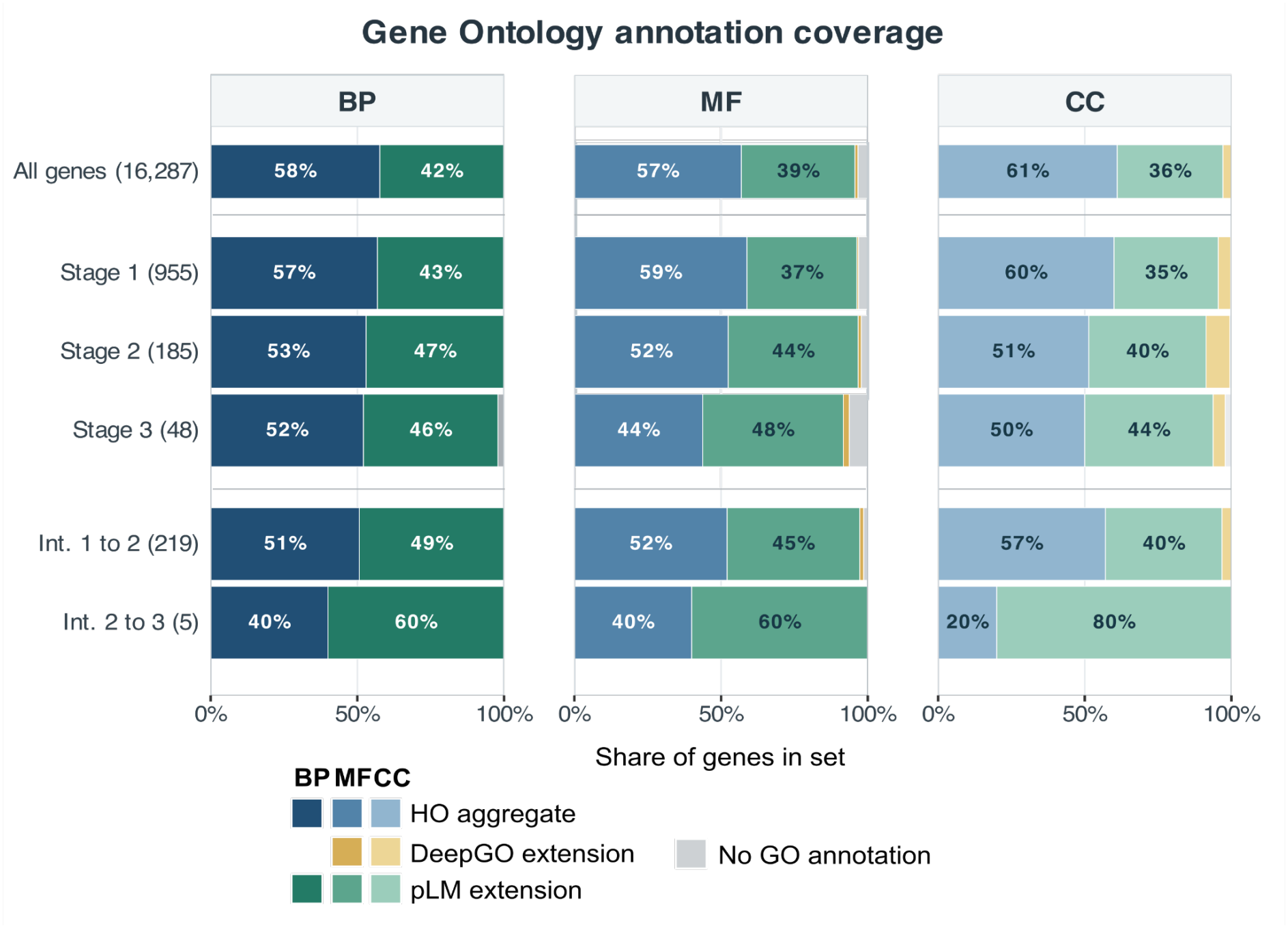
Gene Ontology annotation coverage across the reference gene set and differentially expressed genes. Biological Process (BP), Molecular Function (MF), and Cellular Component (CC) are shown in separate columns. The upper bar shows coverage among all 16,287 reference genes. The remaining bars show stage-specific differentially expressed (DE) genes (Stage 1, *n* = 955; Stage 2, *n* = 185; Stage 3, *n* = 48) and genes with a condition-by-stage interaction (Stage 1 to 2, *n* = 219; Stage 2 to 3, *n* = 5). Within each bar, colours distinguish genes annotated by the HO aggregate (AGG, blue), additional genes covered by protein language model methods (green), additional genes covered by DeepGO or DeepGO+ (yellow), and genes without an annotation from these sources (grey). Darker to lighter shades represent BP, MF, and CC, respectively. Percentages use the full gene set indicated beside each bar as the denominator. The categories show additional gene coverage, not agreement among assigned GO terms or GO enrichment. Although all five stage 2 to 3 interaction genes have annotations in these combined sources, no BP term was significant after FDR correction in the ProtT5 or aggregate enrichment analyses (see main text).

**Table 2.** Gene-level GO annotation coverage by method family. Counts include genes with at least one annotation in BP, MF, or CC, counting each gene once. HO indicates homology-based, pLM comprises ProtT5 and SeqVec; DeepGO/Plus comprises DeepGO and DeepGO+. Method-family annotation counts can overlap. Numbers in parentheses are *newly covered genes*: for pLM, genes without a HO annotation; for DeepGO/Plus, genes without an annotation from either homology or pLM. Thus, DeepGO/Plus predicts terms for many DE genes but adds no further genes to the combined **any-GO** coverage. It does add coverage within individual GO aspects. Annotation coverage does not indicate GO enrichment or prediction accuracy.

| **Gene set** | **Total** | **HO** | **pLM (new)** | **DeepGO/Plus (new)** | **Any annotation** |
|---|---|---|---|---|---|
| All genes | 16,287 | 11,128 | 16,287 (5,159) | 16,287 (0) | 16,287 |
| Stage 1 DE | 955 | 670 | 954 (284) | 954 (0) | 954 |
| Stage 2 DE | 185 | 116 | 185 (69) | 185 (0) | 185 |
| Stage 3 DE | 48 | 28 | 47 (19) | 47 (0) | 47 |
| Stage 1 to 2 interaction | 219 | 147 | 219 (72) | 219 (0) | 219 |
| Stage 2 to 3 interaction | 5 | 2 | 5 (3) | 5 (0) | 5 |

HO provided at least one GO annotation for 40.0-70.2% of the genes in the stage-specific DE and interaction sets, and pLM predictions raised coverage to 97.9-100% (Table 2; Fig. 4); DeepGO and DeepGO+ added no further genes, although they increased coverage within individual GO aspects, particularly CC. Only one stage 1 and one stage 3 DE gene remained without any GO annotation. This coverage is not evidence of enrichment: although all five stage 2-to-3 interaction genes were annotated, no BP term was significant for them (see below).

#### 3.2. Functional annotation points to conserved wound-response themes in early gill regeneration, extended by ProtT5

We tested GO enrichment among the DE genes of each comparison with the HO, ProtT5 and integrated (AGG) annotations, focusing on BP terms (Supplementary Fig. 2; Supplementary Data 4). Terms with BH-adjusted p < 0.05 are reported as significant; terms with nominal weight01 p < 0.01 are used only as exploratory context. Stage 1 (6-8 hpa) exhibited the largest number of significantly enriched BP terms among the stage-specific contrasts (FDR < 0.05). We therefore focused initially on genes upregulated at this stage, corresponding to the early wound-healing response. At FDR < 0.05, these genes were enriched for neuropeptide and G protein-coupled receptor signaling with all three annotation sources (for example, 30 genes for neuropeptide signaling with ProtT5; adjusted p = 1.4 × 10⁻⁸) and for positive regulation of the MAPK cascade with ProtT5 and AGG. ProtT5 additionally recovered negative regulation of endopeptidase activity and killing of cells of another organism, and ProtT5 and AGG recovered peptidyl-tyrosine autophosphorylation and positive regulation of axon regeneration (examined below; Supplementary Fig. 3; Supplementary Data 4). Because GO enrichment can miss pathways represented by few genes, we also examined, gene by gene, the core components and transcriptional targets of signalling pathways associated with regeneration in other animals (Supplementary Fig. 4; Supplementary Data 1 (Table 1.5)). At stage 1, regenerating gills induced the JNK targets *puckered*-like and *Mmp1* and a Fos (*kayak*)-like gene, PDGF/VEGF-like ligands and a PDGF/VEGF receptor-like gene (*Pvr*-like; log2 fold change 5.0), the NF-κB pathway genes *Relish* and *cactus*, and the insulin receptor together with its antagonist *ImpL2*. By contrast, components and readouts of JAK/STAT, Wingless, Hedgehog, Dpp, Notch and Hippo signalling were expressed but not differentially expressed at any stage.

At nominal p < 0.01, HO-based annotations suggested four functional themes: innate immunity and melanization, cell signaling and growth regulation, cellular stress and proteolysis, and cell-state regulation and tissue remodelling (Supplementary Fig. 4). On the same genes, ProtT5 reproduced the homology-based enrichments, mostly as identical terms, and added more specific terms for several candidates (Supplementary Note 2).

Within the innate immunity and melanisation theme, both HO and ProtT5 associated *yellow-like* (CD10516) with melanin biosynthesis and *ple-like* (CD16261) with dopamine biosynthesis, and ProtT5 added a prophenoloxidase-like candidate (CD13380) and terms for melanization defense and peptidoglycan recognition. In the cell signaling theme, *Torso-like* (CD09979) and *Drk-like* (CD01732) were associated with positive regulation of the MAPK cascade, and ProtT5 associated *InR-like* (CD04122) and *Lnk-like* (CD05341) with receptor tyrosine kinase signaling. In the stress and proteolysis theme, ProtT5 annotations of *Lic-like* (CD10495), *Puc-like* (CD11583) and *Sesn-like* (CD02356) pointed to the JNK and mTOR pathways [20, 21]. In the tissue-remodelling theme, metalloprotease candidates such as *Mmp1-like* (CD08713) were associated with collagen catabolism, consistent with the link between EGFR/MAPK signalling, integrins, the extracellular matrix and epithelial integrity in *D. melanogaster* [22, 23]. Candidate genes and their annotations are detailed in Supplementary Note 3.

#### 3.3. pLM reveals additional functional layers associated with early wound healing

GO enrichment also suggested two additional processes in the early response (Supplementary Fig. 5): chromatin organization and RNA-mediated regulation, recovered with all three annotation sets (nucleosome, CC: FDR < 0.05 with HO and AGG; related BP terms at nominal p < 0.01), and lipid turnover and homeostasis, found only with ProtT5 (nominal p < 0.01; exploratory). The former included histone genes and ProtT5-annotated *Dicer-2*, *Argonaute* and *Mov10-like* candidates associated with regulatory RNA-mediated processes [24, 25], in line with the role of epigenetic regulation in *D. melanogaster* regeneration [26, 27] (Supplementary Note 3).

#### 3.4. Temporal transcriptomic analyses reveal changing functional programmes across regeneration stages

Within regenerating gills, GO enrichment of the temporal gene sets (Supplementary Data 4) recovered DNA replication terms during the stage 1-to-2 transition (leading strand elongation; DNA polymerase alpha-like CD07750 and, with ProtT5, *Cdc6-like* CD02611), and tracheal development and morphogenesis terms with ProtT5 and AGG in both transitions. The latter included *Osiris-like* genes (for example CD12307, CD15801 and CD11769), a family involved in protein secretion and cuticle deposition [28], consistent with the regrowth of the gill tracheal arbor. These temporal sets also include changes that occur in control gills (Supplementary Note 3).

#### 3.5. Condition-by-stage interactions reveal differential temporal regulation during regeneration

The 219 early interaction genes were enriched for protein dephosphorylation with HO annotations, including *Ptp4E/Ptp10D-like* CD02327 and *PTP-ER-like* CD13192, and ProtT5 additionally recovered transmembrane receptor protein tyrosine kinase signaling, positive regulation of the MAPK cascade, peptidyl-tyrosine autophosphorylation and positive regulation of axon regeneration. Among JNK pathway genes, the *Fos (kayak)-like* gene CD00076 had a significant early interaction, returning towards control levels by stage 2 (Supplementary Data 1 (Table 1.5)).

Closer examination revealed that the two strongest ProtT5 terms, *peptidyl-tyrosine autophosphorylation* and *positive regulation of axon regeneration*, were supported by the same ten genes, nine of which belonged to a single homologous protein group, the Yellow/MRJP-like protein family (SwiftOrtho group 16172). Excluding these nine genes eliminated all FDR-significant BP terms in the ProtT5 set and all kinase- and axon-related terms in the integrated set, whereas protein dephosphorylation remained significant with the integrated and HO annotations (11 genes, including *Ptp4E/Ptp10D-like* CD02327 and *PTP-ER-like* CD13192; adjusted p = 0.0049 and 8.8 × 10⁻⁵, respectively). Thus, the strongest predicted kinase- and axon-related associations were concentrated within this group, whereas the phosphatase signal was independent of it. This observation prompted a deeper examination of homologous gene families and their transcriptional responses during regeneration (below).

The five late interaction genes, including the phosphatase-associated CD02327 and CD14876, gave no significant BP term.

Most early interaction genes (203 of 219; 92.7%) were already differentially expressed at stage 1, and all five late interaction genes were differentially expressed at stages 1 and 2 but not at stage 3: the regeneration-specific response arises mostly at the earliest stage analysed and fades almost completely by stage 3.

#### 3.6. Gene-family analysis reveals distinct transcriptional responses during gill regeneration

The concentration of genes contributing to the strongest ProtT5 GO enrichments within one homologous group prompted us to ask whether differential expression was similarly concentrated in other families. We tested 8,097 SwiftOrtho groups containing at least one of the 13,894 *C. dipterum* genes analysed by DESeq2 in each of seven comparisons (three stage-specific, two within-regeneration temporal and two condition-by-stage interaction), counting a group as enriched if it passed in at least one (Supplementary Data 5).

Eight groups passed multiple-testing correction in at least one comparison (Fig. 5A). Six were enriched at stage 1, one at stage 2, three among temporal changes within regenerating gills (stage 2 to 3; a comparison that does not account for changes in control gills, see below) and two for the early condition-by-stage interaction (stage1 -to-stage 2). None passed the corrected threshold for stage 3, the stage 1-to-stage 2 transition or the late interaction (stage2 -to-stage 3). The Yellow/MRJP-like (16172) and both Methuselah-like (7843 and 16012) groups were also recovered when the scan was repeated with OrthoFinder orthogroups (Supplementary Note 4).

**Figure 5.**
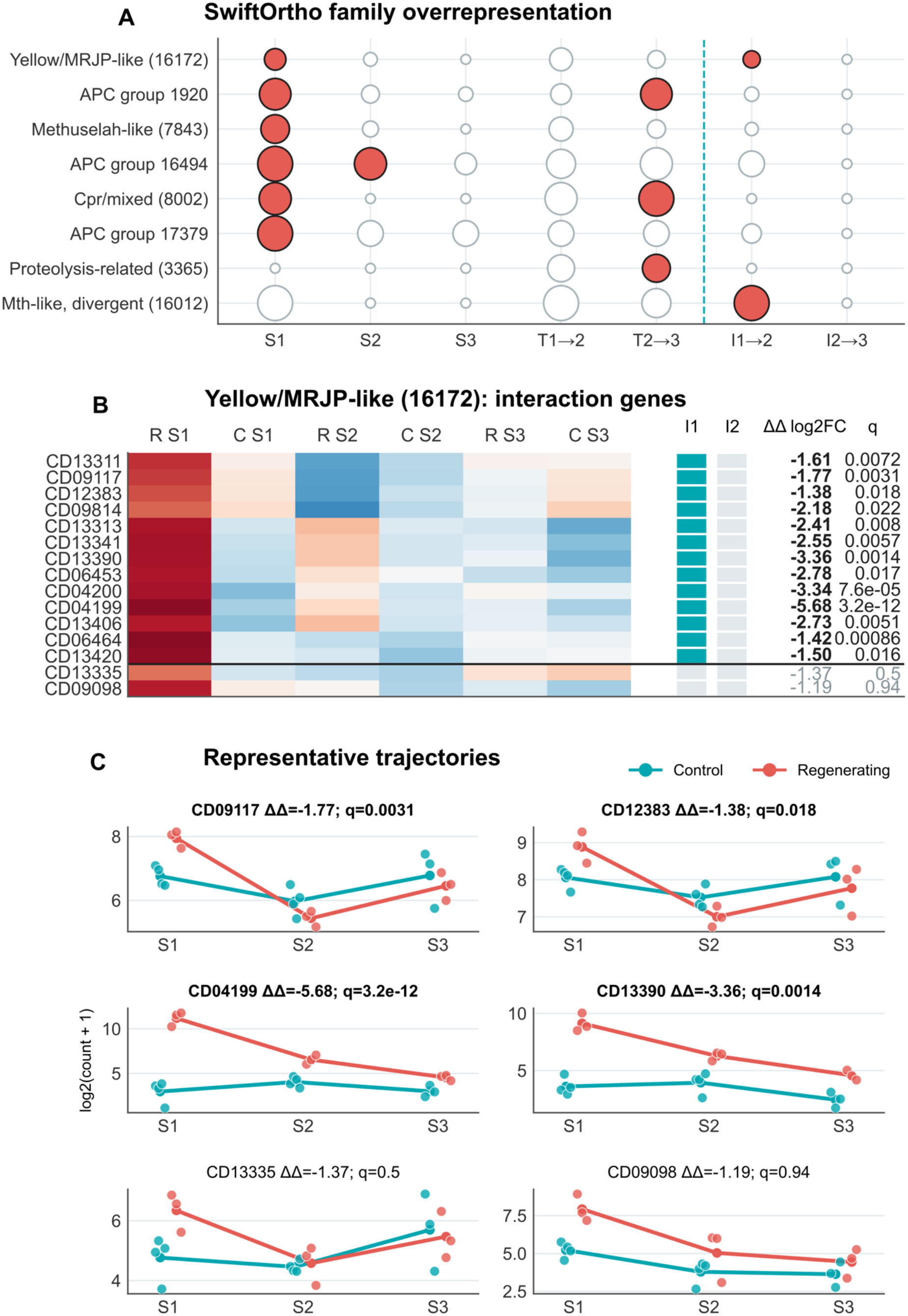
Gene-family enrichment and expression dynamics during Cloeon dipterum gill regeneration. **A** One-sided over-representation of significant genes in the eight SwiftOrtho APC groups with family-level significance in at least one of seven comparisons. S1-S3, stage-specific differential expression (DE) between regenerating and control gills; T1→2 and T2→3, temporal DE within regenerating gills; I1→2 and I2→3, condition-by-stage interactions (whether the temporal change differs between regenerating and control gills); the dashed line separates the comparison types. Filled coral circles, BH-adjusted family p < 0.05 (correcting across the 8,097 groups with at least one DESeq2-tested *C. dipterum* gene, within each comparison); open grey circles, not significant at the family level, although individual members may be DE (for example, all three genes of the divergent Methuselah-like group 16012 at stage 1). Bubble size, fraction of tested members meeting the gene-level criterion. Group names derive from fly GO mappings where available and are provisional; universe, 13,894 DESeq2-tested genes. The Yellow/MRJP-like group 16172 (13 of 73 tested members; adjusted p = 7.88 × 10⁻⁷) and the divergent Methuselah-like group 16012 (three of three; adjusted p = 0.0156; Supplementary Fig. 7) are enriched for early interaction genes. **B** The 13 group-16172 genes with significant early interactions, followed (below the horizontal line) by two stage 1 DE genes without early interaction (CD13335, CD09098). Columns: condition-stage means of log₂(normalized count + 1), centred and scaled per gene over the 20 samples, so colours show trajectories within a gene, not abundance between genes. Teal strips, significant early (I1) and late (I2) interactions; ΔΔ log₂FC, early interaction coefficient (stage 1-to-2 change in regenerating minus control gills; negative, a larger decrease in regenerating gills); q, BH-adjusted p-value. All 73 genes are shown in Supplementary Fig. 6. **C** Expression of four early interaction genes (CD09117, CD12383, CD04199, CD13390) and the two non-interaction genes. Points, biological samples; lines, condition-stage means (teal, control; coral, regenerating); y axis, log₂(normalized count + 1), with ranges differing among genes; titles give ΔΔ log₂FC and q. DE thresholds: stage-specific, adjusted p < 0.05 and |log₂FC| > 1; temporal and interaction, adjusted p < 0.05.

The putative Yellow/MRJP-like group (16172) had the strongest early-interaction signal. Of its 80 assigned gene models, 73 were represented in the RNA-seq analysis, and 13 had significant early interactions. This exceeded the frequency outside the group (13/73 versus 206/13,821; one-sided Fisher test, p = 9.73 × 10⁻¹¹; family-level adjusted p = 7.88 × 10⁻⁷). The group was also enriched for stage 1 differentially expressed genes (24/73; adjusted p = 3.47 × 10⁻⁷). Although 28 members changed significantly within regenerating gills between stages 1 and 2, family-level enrichment for that transition did not pass correction across the complete group set (adjusted p = 0.0588).

Across the seven comparisons, 36 of the 73 tested Yellow/MRJP-like genes had at least one significant gene-level result (Supplementary Data 6). Twenty-four were differentially expressed at stage 1, six at stage 2 and none at stage 3; 28 and 14 changed within regenerating gills during the early and late temporal transitions, respectively. All 13 genes with significant early interactions decreased in expression within regenerating gills between stages 1 and 2, but showed distinct later trajectories (Fig. 5B,C; Supplementary Fig. 6). In control gills, only one of them (CD09814) changed significantly over the same interval, in the same direction but less markedly (log2 fold change −1.1, versus −3.3 in regenerating gills). Thus, the group showed a prominent early response, while only a subset had temporal changes that differed significantly from intact controls.

These 13 genes also had heterogeneous predicted functions. Nine contributed to the previously identified axon-regeneration- and kinase-related ProtT5 GO associations. Three additional genes (CD06453, CD13341 and CD13406) had predictions related to defense against microorganisms, and CD06464 had a prediction related to melanin biosynthesis. CD13313, among the nine GO-driver genes, also had defense-related predictions. All four additional interaction genes had an HO extracellular-region annotation but no HO BP assignment. These predictions suggest possible roles within the group.

Other groups showed different patterns. Two groups were enriched only among temporal changes, which also occur in control gills: proteolysis-associated group 3365 (stage 2 to 3; 14/23 tested genes; adjusted p = 0.00432) and group 8002, whose transferred labels are inconsistent (stage 1, 5/6, adjusted p = 0.0139; stage 2 to 3, 6/6, adjusted p = 0.0289). Neither was enriched for condition-by-stage interactions, so their changes are not regeneration-specific. *Methuselah-like* receptor (group 7843) was enriched at stage 1 (9/14; adjusted p = 1.30 × 10⁻⁴).

A second *Methuselah-like* group (16012) was enriched among early-interaction genes (3/3 tested members; adjusted p = 0.0156; Supplementary Fig. 7). None of its members had a homology-based annotation, but ProtT5 predicted “G protein-coupled receptor activity”, “G protein-coupled receptor signalling”, “plasma membrane localisation” and “response to starvation” for all three, and their best BLAST hits in *D. melanogaster* were *Methuselah* and *Methuselah-like* receptors (23-28% identity over 270-640 residues).

The two *Methuselah-like* groups differ in composition and genomic organisation. The Group 7843 is a conserved family with members in *D. melanogaster*, *Bombyx mori*, *Tribolium castaneum*, *Thrips palmi*, *Cryptotermes secundus* and *Daphnia pulex*, and its *C. dipterum* genes form clusters on chromosomes 1 and 2 of the chromosome-level assembly, with two further loci on chromosome 4. The *Methuselah-like* (Group 16012) contains only *C. dipterum* genes among the 21 proteomes used for orthology inference; its three genes share ∼63% identity with each other but only ∼27% identity, over about 60% of their length, with members of group 7843, and map to dispersed loci on chromosomes X and 3, one of them next to an additional copy annotated in the newer assembly; these matches are 92-95% identical at the protein level, and the original CD06903 model joins the *Methuselah-like* gene with a neighbouring centromere protein S-like gene. Searches of NCBI RefSeq insect proteins found close relatives (45-58% identity over most of their length) only in another baetid mayfly, *Neocloeon triangulifer*, whereas proteins from other insects were at most ∼30% identical over comparable lengths, indicating a mayfly-specific lineage within the ancient *Methuselah/Methuselah-like* receptor family [29, 30] (Supplementary Fig. 7D).

The early response therefore involves two *Methuselah-like* lineages: the conserved family, with nine of its 14 genes differentially expressed at stage 1 (eight up-regulated) but a single early-interaction gene (CD00224), and the mayfly-specific lineage, whose three genes were induced 6- to 15-fold at stage 1 and declined by stage 2, whereas their expression in control gills remained stable. As for the *Yellow/MRJP-like* group, the predicted function of this lineage comes from ProtT5 annotation, although its small size limits interpretation.

Three groups without reliable fly-derived functional names also passed multiple-testing correction (BH-adjusted family p < 0.05): group 1920 at stage 1 and during the later transition (8/10 in each); group 16494 at stages 1 and 2 (6/6 and 5/6); and group 17379 at stage 1 (4/4; Fig. 5A; Supplementary Fig. 8). Their small sizes, the concentration of some models on individual scaffolds, and overlapping annotations within groups 1920 and 3365 warrant caution when interpreting these as independent paralogs.

To assess the genomic representation of the *Yellow/MRJP-like* group, we examined the nine gene models contributing to the strongest ProtT5 GO enrichments. They occupied non-overlapping annotated intervals on five scaffolds of the original assembly, and pairwise global amino-acid identities ranged from 25.0% to 90.3%. Correspondences with a newer chromosome-level assembly remained ambiguous, preventing a reliable estimate of independent paralog number (Supplementary Fig. 9). Group 16172 is not restricted to *C. dipterum*: the SwiftOrtho analysis also placed one protein each from *D. melanogaster* (yellow-g2), *Thrips palmi* and T*ribolium castaneum* in it, against 80 *C. dipterum* gene models. Searches of NCBI RefSeq insect proteins with the nine GO-driving members returned only distant yellow-family proteins (at most ∼32% identity over at least half of their length), including a single protein of the baetid mayfly *Neocloeon triangulifer* (28% identity over 46% of its length), indicating that the expansion of this lineage is specific to *C. dipterum* among the insects sampled.

Together, the complete SwiftOrtho scan identifies several family-associated transcriptional responses and confirms a strong early interaction signal in group 16172. That signal is independent of the ProtT5 predictions that first drew attention to the group, while its predicted functions and evolutionary relationships remain unresolved.

#### 3.7. The early wound response requires early sampling

To distinguish reproducible responses from those specific to the early phase sampled here, we re-analysed the raw reads of the previous study of *C. dipterum* gill regeneration [10] with our pipeline and thresholds (Methods; Supplementary Data 7). That experiment removed whole gills and sampled after the first (2-3 dpa) and second (4-5 dpa) moults, so it included no wound-healing stage. Later responses were reproducible: half of the genes differentially expressed at our stage 2 (88 of 172 tested in both datasets) were also differentially expressed at 2-3 dpa, 85 in the same direction (odds ratio 3.6; p = 6 × 10⁻¹⁶), and all 23 stage 3 genes shared with the 4-5 dpa set changed in the same direction. The main themes reported in that study, except neddylation, were recovered with our annotations, also among genes without a Dme-orth (Supplementary Note 5).

The early response, by contrast, was specific to our sampling. Overlap with our stage 1 was lower (251 of 810 genes; 70% in the same direction). The JNK targets *puc-like* and *Mmp1-like*, the *Fos (kayak)-like* gene, the NF-κB pathway genes *Relish* and *cactus*, the insulin receptor and *ImpL2*, the mayfly-specific *Methuselah-like* receptors (group 16012; Supplementary Fig. 7) and the *Yellow/MRJP-like* family were up-regulated at stage 1 but not at either time point of the previous study, where *Mmp1-like* was instead down-regulated. The *Yellow/MRJP-like* group was not enriched in the previous dataset under any of the thresholds tested, and its few differentially expressed members were mostly down-regulated (Supplementary Data 7). Thus, later regeneration-associated changes were reproducible across both experiments, whereas the wound-healing response, including the *Yellow/MRJP-like* family and the *Methuselah-like* receptors, is revealed only by early sampling.

## Discussion

Our study extends the characterisation of *C. dipterum* gill regeneration to the earliest response to amputation and integrates protein language model-derived annotations with homology-based approaches. Previous work identified DNA replication, cell proliferation, chromatin regulation and protein homeostasis, including a functional role for neddylation, in gill regeneration [10]; capturing the wound-healing phase reveals an extensive early response involving innate immunity, melanisation, signalling and tissue remodelling, which fades as tissue organisation is restored.

The early transcriptional response suggests a close relationship between wound healing and the initiation of regeneration. Phenoloxidase-related proteins, proteases and signalling components represent candidates for investigating the mechanisms coordinating wound sealing, extracellular remodelling and cellular responses to injury. In particular, the association with receptor-mediated signalling and MAPK regulation suggests potential connections between injury recognition and subsequent growth and tissue organisation. These observations are consistent with studies in diverse regeneration models, including *D. melanogaster*, salamanders, zebrafish and planarians, in which immune and stress-related pathways contribute to regenerative responses beyond their immediate wound-healing roles [31–36].

The pathways engaged at 6-8 hpa (Supplementary Fig. 4) resemble the early injury response of *D. melanogaster*. JNK signalling is required for wound healing and regeneration of imaginal discs [37, 38], and its targets include the feedback phosphatase *puckered* [39] and *Mmp1*, which is required for re-epithelialisation [40]. The PDGF/VEGF-like ligand *Pvf1* and its receptor *Pvr* initiate wound-induced epidermal cell migration in *D. melanogaster* larvae and control blood cell survival [41, 42], so the strong early induction of their *C. dipterum* counterparts could contribute to wound closure; whether it also involves haemocytes, patrolling macrophage-like cells, remains to be tested. The transient induction of *Relish* and *cactus* links the immune signature to *NF-κB* signalling[43], and the joint induction of the insulin receptor and the insulin antagonist *ImpL2* [44] may reflect changes in insulin signalling in the injured gill. In contrast, we found no transcriptional response of JAK/STAT signalling, although JAK/STAT and Wingless signalling are central to imaginal disc regeneration [45–47] and JAK/STAT regulates leg regeneration in *Harmonia axyridis* [8]. These pathways may act post-transcriptionally or in few cells, which whole-gill RNA-seq would not detect, and the rapidly evolving *Unpaired* cytokines and the regeneration-checkpoint peptide *Dilp8* [48, 49] could not be identified by sequence similarity. Finally, *Wnt2*, *Wnt5*, a *Delta-like* gene and the ecdysone-response genes *Hr3* and *Eip75B* changed strongly between stages in both regenerating and contralateral gills, consistent with a moult-related ecdysone pulse [50] rather than a regeneration-specific response.

Protein language model-derived annotations substantially extended the interpretation of these responses. Beyond the conserved processes recovered with HO annotations, ProtT5 highlighted chromatin organisation, RNA-mediated regulation and lipid homeostasis (exploratory p < 0.01); the former fit the increasing evidence for chromatin accessibility, enhancer regulation and epigenetic mechanisms in regeneration [26, 27, 51, 52]. Nevertheless, increased annotation coverage and specificity do not necessarily imply greater functional accuracy, particularly for proteins lacking experimentally characterised homologues.

Strong ProtT5 enrichments for *peptidyl-tyrosine autophosphorylation* and *positive regulation of axon regeneration* prompted us to inspect their contributing genes. Both terms were supported by the same ten genes, nine of which belonged to a putative Yellow/MRJP-like family. Excluding those nine genes removed the kinase- and axon-related enrichments, whereas protein dephosphorylation remained significant. The GO predictions therefore served as a useful lead, while the specific functions they propose need verification. A separate analysis of differential expression across SwiftOrtho groups then identified eight enriched families, with the Yellow/MRJP-like group showing the strongest early interaction signal.

The Yellow/MRJP family has diversified extensively during insect evolution, with members associated with pigmentation, cuticle formation, extracellular organisation and other aspects of insect physiology [53]. Some family members have also been implicated in eggshell formation and stabilisation [54, 55]. Given the prominent melanisation and tissue remodelling observed during early gill regeneration, some *C. dipterum Yellow/MRJP-like* proteins may participate in wound-associated extracellular processes. The heterogeneous expression trajectories of family members suggest differences in their transcriptional regulation, potentially reflecting distinct biological roles. However, their precise functions, evolutionary relationships and number of independent paralogues remain unresolved. The group identified here belongs to this family but represents a lineage expanded in *C. dipterum*, whose closest relatives in other insects, including another baetid mayfly, share only about 25-32% identity.

Other significantly enriched families, including Methuselah-like receptor candidates and proteolysis-associated proteins, further suggest that gene-family-associated transcriptional responses are an important aspect of gill regeneration. Methuselah (*Mth*) and Methuselah-like (*Mthl*) genes encode G protein-coupled receptors, first characterised for their roles in lifespan and stress resistance in *D. melanogaster* [30]. Originally thought to be insect-specific, the family is ancient in animals, has undergone repeated losses and expansions, and acquired its characteristic ectodomain during its expansion in arthropods [29]. The divergent receptors of group 16012 represent one such lineage-specific expansion: they have close relatives in *N. triangulifer* and therefore form a mayfly lineage. As with the *Yellow/MRJP-like* group, families without informative homology-based annotation were brought to attention by ProtT5 predictions combined with family-level analysis of the regeneration response. Their early induction may be relevant to wound healing. In *D. melanogaster*, epithelial wounding releases proteases that activate Growth-blocking peptides (Gbps) by proteolysis; the activated Gbps bind the receptor *Mthl10*, which triggers a calcium wave that spreads from the wound [56] and is required to restore epithelial tension [57]. Although neither *C. dipterum* group has a one-to-one *D. melanogaster* orthologue, the transcriptional up-regulation of Methuselah-like receptors in regenerating gills could be related to this epithelial function. Our analysis also identified genes annotated as involved in proteolysis; although some of them may act intracellularly, their increased expression could enhance Gbp activation and the ensuing Mthl-mediated response, in addition to contributing to tissue remodelling. Further studies should test whether gill wound healing and the onset of regeneration require this mechanism.

Our study shows how protein language model predictions can guide biological investigation beyond increasing annotation coverage. The proposed GO functions of the identified proteins remain hypotheses, but examining the genes behind those predictions revealed a statistically supported family-level transcriptional response. Combining functional predictions with expression dynamics and evolutionary relationships thus offers a productive way to investigate regeneration in organisms with incomplete functional annotation.

## Methods

### 1 Experimental design

#### 1.1 Cloeon dipterum culture

*Cloeon dipterum* has been cultured under controlled laboratory conditions for several generations. The culture room was maintained at 22 ± 1 °C, with a 12:12 h light:dark photoperiod and continuous water aeration provided by a pumping system. The aquatic nymphs were reared in 500 mL beakers containing water supplied by the CABD fish facility and were fed either algae or a mixture of boiled chard, thistle, spinach, and green beans, depending on algae availability [58].

Adults were collected after the final molt and maintained individually in 50 mL Falcon tubes. Forced copulation was performed under a stereomicroscope using extra-fine forceps (Dumont #55 Forceps, Item No. 11255-20). Gravid females were maintained in Petri dishes and transferred to water after approximately 15 days to allow egg hatching and initiate a new generation.

#### 1.2 Sample collection

Animals were fed either algae scraped from tanks in the in-house fish facility or a mixture of boiled chard, thistle, and spinach when algae were unavailable. Water was changed at least once per week for animals fed algae and several times per week for those fed the vegetable mixture.

For each biological replicate, individuals derived from the same progeny were collected at 21 days after eclosion (dae). Animals were selected when the wing pads extended to the level of the first abdominal segment, providing a consistent developmental criterion across all samples.

#### 1.3 Experimental procedure

We conducted bulk RNA-seq to identify and quantify transcriptional changes in regenerating gills at three time points: wound healing (∼6-8 hours post-amputation, HPA), early regeneration (∼2-3 days post-amputation, DPA), and recovery (7 Dpa). For wound healing, amputated gills were collected after 6-8 hours post-amputation, when a pigmented wound became visible. At each time point, we sampled a diverse pool of insects originating from different mothers that coexisted in the same controlled ecosystem under identical conditions of temperature, water, light, and feeding with algae and chard, depending on seasonal availability. Each biological replicate consisted of approximately 200 gills (five gills from each of ∼40 nymphs).

For the early regeneration and recovery stages, ∼40 individuals per replicate were subjected to amputation at the medial part of the gills on one flank, while the contralateral gills were collected as controls. Three biological replicates were performed for both regeneration and control samples at each time point, except for the controls in wound healing and early regeneration, where four biological replicates were used due to the higher quality of the material obtained.

Live individuals were anesthetized on ice to reduce gill movement. The distal halves of five gills on one flank were amputated with micro-dissecting scissors (No. 15000-04 Vannas Spring Scissors, 2 mm cutting edge) under a binocular scope. The five unoperated contralateral gills were collected as controls using extra-fine forceps (Item No. 11255-20 Dumont #55 Forceps), previously disinfected with 96% ethanol.

Operated and contralateral control gills were placed separately into Eppendorf tubes containing lysis buffer and immediately snap-frozen in liquid nitrogen.

Per biological replicate (regeneration and control), ∼200 regenerating gills and ∼200 contralateral gills from ∼40 insects were collected from the same progeny. In total, approximately 4,000 gills (20 samples of ∼200 gills) were obtained across the experiment. Total RNA was extracted using the RNAqueous™-Micro Total RNA Isolation Kit (Invitrogen). Reverse transcription, cDNA synthesis, amplification, and sequencing were performed at the Centro Nacional de Análisis Genómico (CNAG, Barcelona, Spain).

#### 1.4 Bulk RNA-sequencing

For bulk RNA-sequencing, 20 biological samples (three or four per condition and stage) of stranded bulk mRNA-seq were each sequenced on two lanes as technical replicates, yielding 40 lane-level libraries (80 FASTQ files for paired-end reads); lanes were summed per sample before analysis. Approximately 30 million paired-end reads per sample with a read length of 50 bp were generated on an Illumina NovaSeq 6000 platform, corresponding to ∼57 Gb of sequence data (performed at CNAG, Barcelona, Spain; see Supplemental Files).

### 2. Computational Methods

#### 2.1 RNA-seq processing and differential expression analysis

##### Read quality assessment

Raw RNA-seq reads were assessed with FastQC, run from R using the fastqcr package. The number of FASTQ records in each input file was determined using the ShortRead package.

##### Read alignment and gene-level quantification

The *C. dipterum* reference genome assembly CLODIP2 (GenBank accession GCA_902829235.1) was indexed from the FASTA file GCA_902829235.1_CLODIP2_genomic.fna using buildindex in Rsubread (version 2.4.0). RNA-seq reads were aligned to the indexed reference genome using align in Rsubread. Gene-level counts were generated using featureCounts in Rsubread and the corresponding gene annotation file (GCA_902829235.1_CLODIP2_genomic.gff). The resulting raw gene count matrix was used as input for differential expression analysis with DESeq2.

Differential expression analyses were performed using DESeq2 [59]. Raw gene counts and sample metadata was used to construct the DESeq2 datasets. Technical replicates (two) were collapsed, and genes with fewer than 15 total counts across samples were excluded. Size factors and dispersion parameters were estimated using DESeq2, and sample relationships were assessed by principal component analysis of regularized log-transformed counts (Supplementary Fig. 10).

Three complementary analyses were performed to characterize transcriptional responses during regeneration:

###### Stage-specific differential expression

At each of the three stages, regenerating gills were compared with their intact contralateral controls using DESeq2 Wald tests (design = ∼ condition). Genes were considered differentially expressed at a FDR *p*-value < 0.05 and |log₂ fold change| > 1 for all stages.

###### Temporal differential expression

Changes within regenerating gills were examined separately for the Stage 1-to-Stage 2 and Stage 2-to-Stage 3 transitions. For each transition, a negative binomial generalized linear model incorporating condition, stage and their interaction was fitted (design = ∼ condition + stage + condition:stage), with stage treated as categorical. Temporal changes within regenerating gills were estimated by combining the stage and interaction coefficients, and significance was assessed using Wald tests. These comparisons identified genes whose expression changed between successive stages within regenerating gills, regardless of whether similar changes occurred in intact controls.

###### Condition-by-stage interactions

Using the same models, interaction coefficients were tested to identify genes whose temporal expression changes differed significantly between regenerating and intact gills. Thus, interaction analyses distinguished differential temporal regulation between conditions from temporal changes shared by both conditions. For temporal and interaction analyses, genes were considered significant at an adjusted *p*-value < 0.05, without an additional fold-change threshold. GO enrichment analyses used these gene sets without additional filtering: the stage-specific up- and down-regulated genes, 2,398 and 2,065 temporal genes, and 219 and 5 interaction genes.

An additional overall condition-by-stage interaction analysis was performed using a likelihood ratio test comparing the full model (∼ condition * stage) with the additive model (∼ condition + stage), with stage represented numerically to assess differences in linear trends across the three stages.

To investigate the relationship between the early injury response and subsequent differential temporal regulation, significant interaction genes were cross-referenced with the stage-specific differentially expressed gene sets. Manuscript stages 1, 2 and 3 correspond to 6-8 h, 48-72 h and 7 days after amputation, respectively.

##### Signalling pathway genes

Core components and transcriptional targets of 13 signalling pathways associated with regeneration (169 *D. melanogaster* genes; Supplementary Data 1 (Table 1.5)) were assigned to *C. dipterum* genes with a two-step BLASTP search [60]. All *D. melanogaster* isoforms were searched against the *C. dipterum* proteome (E-value < 10⁻⁵), and each candidate was searched back against the *D. melanogaster* proteome; a *C. dipterum* gene was assigned when the pathway gene was its best hit, and reciprocal best hits were recorded. Differential expression of the assigned genes was taken from the analyses above.

##### Pathway schematics

Genes up-regulated at stage 1 were placed in the pathway schematics (Supplementary Figs. 4 and 5) according to their *D. melanogaster* orthologs, identified by reciprocal best hits (section 3, functional annotation sources) and by two-way BLASTP (all isoforms of the *D. melanogaster* protein against the *C. dipterum* proteome, e-value < 1e-10, and each candidate back against the *D. melanogaster* proteome). Genes supported by only one of the two methods, or belonging to expanded families, are labelled “-like”. For genes differentially expressed at stage 1, box outlines indicate whether the GO term corresponding to the step drawn is assigned to the gene by the homology-based annotation (HO), by the ProtT5 predictions, or by both; components whose ortholog is annotated but not differentially expressed have a grey outline, and components without an identified ortholog have no outline or identifier. They reflect annotation, not enrichment; enrichment support for each association is reported separately (Supplementary Data 4).

#### 2.2. Functional enrichment and annotation analyses

Gene Ontology (GO) enrichment analyses were performed with three gene-level annotation mappings, built for each gene and GO aspect from the individual method predictions: homology-based (HO; union of UniProt *Dme-orth*, OrthoFinder, SwiftOrtho and HMMER transfers), ProtT5-first (T5; ProtT5 predictions or, for genes without them, SeqVec, then homology-based, then DeepGO+ annotations) and homology-first integrated (AGG; homology-based annotations or, for genes without them, ProtT5, SeqVec and DeepGO+ annotations, in that order). Biological Process (BP), Molecular Function (MF), and Cellular Component (CC) were analyzed independently; BP results are reported in the text, and MF and CC results are provided in Supplementary Data 4. The mappings supplied to enrichment were keyed by CD gene identifier, with duplicate GO terms removed for each gene. Redundant parent terms were also removed (Methods 3.3); because topGO propagates each gene’s annotations to all ancestor terms, this does not change the enrichment tests, and all BP, MF and CC results were identical with and without it. Thus, protein records sharing a CD ID entered the analysis as one gene, which could contribute only once to any given GO term. Prediction files keyed by a gene symbol were mapped to the corresponding CD identifiers, and where one UniProt entry lists several gene models encoding an identical protein (121 entries), the entry’s annotations were assigned to each of those gene models; this applies to all annotation sources, gene counts and enrichment tests.

For each annotation source and ontology, the background comprised the 13,894 DESeq2-tested genes with at least one annotation in the corresponding mapping (BP: 8,808 HO and 13,880 T5 and AGG genes; MF: 8,662 and 13,387; CC: 9,334 and 13,874). Enrichment was evaluated using topGO [61] with the weight01 algorithm and Fisher’s exact test. BH correction was applied to GO-term p-values within each gene set, annotation source, and ontology. Terms with adjusted p < 0.05 were considered significant. Terms with nominal weight01 p < 0.01 but adjusted p ≥ 0.05 were examined only as exploratory context and are labelled as such in the text, Supplementary Figs. 3 and 5 and Supplementary Data 4.

Significant terms were examined alongside their contributing genes and annotation provenance. Homology-based and ProtT5 annotations and enrichments were compared as described in Supplementary Note 2.

To assess whether the strongest early-interaction enrichment signals depended on a small group of homologous genes, the BP and MF analyses were repeated after removing nine genes assigned to SwiftOrtho group 16172 (Yellow/MRJP-like) from the selected interaction set. The original source-specific background was retained, including those nine genes as unselected background genes. This analysis did not change their differential-expression statistics or GO predictions.

### 3. Functional annotation sources

The protein sequences of the *C. dipterum* reference proteome (UP000494165) were downloaded from UniProt in January 2024 and are identical in releases 2023_05 and 2024_01. The reference GO annotation used in all analyses (the Dme-orth annotation) consists of the GO terms of *D. melanogaster* UniProt entries, retrieved through the UniProt RESTful API (release 2024_01), transferred to their *C. dipterum* reciprocal best hits (Section 3.1). The GO annotations that UniProt itself assigned to *C. dipterum* proteins (July 2023; 9,934 genes) served as the reference for evaluating the predictors (Supplementary Fig. 1). To place predicted terms in the ontology, parent-child relationships and distances to the root of the GO graph were computed with the GOfuncR R package [62]; 18,207 of the 18,298 GO terms predicted by any method were present in its ontology graph.

#### 3.1 Homology-Based Methods

To establish additional functional predictions based on evolutionary conservation, we applied several HO approaches. Reciprocal best hits (BBH) were computed between *C. dipterum* and *D. melanogaster* using the sequence suite (https://github.com/Computational-conSequences/SequenceTools) employing highly sensitive DIAMOND alignments [63] to detect putative orthologs. GO terms of these *D. melanogaster* orthologs (from their UniProt entries) were transferred to *C. dipterum* genes and used as the reference annotation (Dme-orth). For genes without them, functional information was inferred using SwiftOrtho [18], OrthoFinder [11], and HMMER [19].

SwifOrtho clusters proteins by similarity into broad homology groups, so whole families stay together (i.e. the *Yellow* family is one group of 80 genes, and the conserved *Mth-like* group is one group of 14). However, OrthoFinder defines orthogroups as the genes descended from one ancestral gene in the last common ancestor of the species analysed. With 21 mostly distant species and no other mayfly, a divergent *Cloeon* expansion gets cut into several *Cloeon*-only orthogroups (*Yellow* into 8, the *Mth-like* group into 6). That splitting depends on sequence divergence and on which species were included, not only on biology. Therefore, for the family analyses we used SwiftOrtho APC groups.

SwiftOrtho was run using an “all-vs-all” homology search with seed patterns optimized for eukaryotes (1011111,11111). Orthology inference required ≥60% alignment coverage and ≥60% sequence identity, followed by clustering with the Affinity Propagation Clustering (APC) algorithm. OrthoFinder was executed on a high-performance computing environment (48 cores, 180 GB RAM) using multiple sequence alignments (MSA) and phylogenetic reconstruction with FastTree [64], resulting in 8,210 (out of 32,687 groups) orthogroups containing *C. dipterum* genes. SwiftOrtho and OrthoFinder used the same 21-species group: *C. dipterum* together with *Actinia tenebrosa*, *Bombyx mori*, *Caenorhabditis elegans*, *Capsaspora owczarzaki*, *Ciona intestinalis*, *Ciona savignyi*, *Crassostrea gigas*, *Cryptotermes secundus*, *Daphnia pulex*, *Drosophila melanogaster*, *Hydra vulgaris*, *Mytilus coruscus*, *Nematostella vectensis*, *Octopus vulgaris*, *Oikopleura dioica*, *Strongylocentrotus purpuratus*, *Stylophora pistillata*, *Thrips palmi, Tribolium castaneum*, and *Trichoplax adhaerens* (Supplementary Data 1 (Table 1.6)). The proteomes were retrieved in January 2024. Since then, UniProt has replaced the *Hydra vulgaris* proteome used (UP000694840, now excluded as over-represented) with a new reference proteome (UP001652625), has reassigned the *Octopus vulgaris* proteome (UP000515154) to *Octopus sinensis*, and has renamed *Crassostrea gigas* as *Magallana gigas*; in the other 20 proteomes, at least 98.3% of the proteins used remain in UniProtKB (release 2026_04). These changes do not affect our results: all analyses used the January 2024 sequences, which are provided with the data, and annotations transferred only from *H. vulgaris* orthologs (37 of 44,995 HO BP gene-term pairs) do not contribute to any significant enrichment. HMMER was used to annotate protein domains against the PfamA database [65] (hmmscan; E-value < 0.001). The searches were run in June 2023, when Pfam release 35.0 was current. Overlapping hits were resolved by keeping the hit with the best E-value and the longest coverage (minimum alignment coverage 70%). GO terms were transferred from the domains with the pfam2go mapping of 9 May 2023 (Gene Ontology release 2023-06-11; https://release.geneontology.org/2023-06-11/ontology/external2go/pfam2go), which yielded GO annotations for 5,231 genes (BP 3,112; MF 4,152; CC 600). As seen (Supplementary Fig. 1A,B), we could annotate most proteins of the proteome using alternative methods, and the methods annotated a substantial fraction of unannotated proteins (Supplementary Fig. 1B).

No other mayfly was included in the orthology analyses. The only other Ephemeroptera proteome in UniProt, that of *Ephemera danica* (UP000525554; 18,562 proteins from genome assembly GCA_000507165.2), is excluded from UniProtKB because the assembly was flagged as contaminated, so its proteins carry no UniProt annotation. The remaining UniProtKB entries for other mayflies (1,047 entries from 348 species; UniProt release 2026_04) are mostly fragments of phylogenetic marker genes, such as cytochrome c oxidase subunit I, histone H3 and elongation factor 1-alpha, whose GO terms derive from the same automatic pipelines as those of *C. dipterum* and would therefore not provide an independent reference.

#### 3.2 Deep Learning-Based Methods

In parallel, we applied different deep learning approaches for functional prediction. DeepGO and DeepGO+ [66, 67] were used to infer GO terms by integrating neural network models with other features. In addition, we used protein language models (pLMS), which embed protein sequences into high-dimensional vector representations. Specifically, ProtTrans (ProtT5) [68] and SeqVec [69] embeddings were generated for all *C. dipterum* proteins using Bioembeddings [70] (https://docs.bioembeddings.com/v0.2.3/). Embeddings were computed on an NVIDIA GeForce RTX 3090 Ti GPU (24 GB VRAM), and annotation transfer was performed with goPredSim [71], which compares the query embeddings with those of a lookup set of GO-annotated proteins (GOA 2022) provided by the authors; this approach was later reimplemented and extended in FANTASIA [13] to a large scale settings. Euclidean distances were selected and further scaled to a reliability index (0-1), and only the annotation from the closest embedding (k=1) was transferred. All GO terms of that closest reference protein were transferred for each GO aspect, and the predictions for the protein isoforms of each gene were combined at the gene level.

#### 3.3 Aggregated Annotation Strategy (AGG, homology first)

To maximize coverage while balancing evolutionary conservation based on sequence homology, with prediction novelty, we developed a hierarchical aggregation pipeline. First, UniProt Dme-orth (GO terms of *D. melanogaster* reciprocal best hits) were assigned to *C. dipterum* genes. Genes without them were subjected to HO predictions from SwiftOrtho and OrthoFinder, providing orthologous sequences from 21 selected species (Supplementary Data 1 (Table 1.6)). Remaining unannotated genes were analyzed for conserved protein domains with HMMER. For sequences lacking both ontological and domain-based annotations, protein language model predictions (ProtT5, SeqVec) were applied. In these files, ProtT5 and SeqVec predictions were combined. Finally, DeepGO+ was used for genes without any previous annotations. In every final annotation set, redundant parent terms were then removed for each gene and GO aspect after the predictions for the protein isoforms of a gene had been combined and after source selection: a term was removed when a more specific term assigned to the same gene and aspect is reachable from it exclusively through is_a and/or part_of relations (GO.db 3.19.1; GO release of 17 January 2024). Terms connected only through regulates relations, and broad terms without a more specific assigned descendant were retained; unrecognised or obsolete GO identifiers were retained and logged, and the original prediction files were kept unchanged. These pre-built aggregation files were used for annotation coverage (Tables 1 and 2, Figs. 2 and 4, Supplementary Data 1) and Fig. 3; GO enrichment used the gene-level mappings described in Methods 2.2, in which the homology sources are combined as a union and ProtT5 precedes SeqVec. We also applied a homology-only aggregation scheme, restricted to Dme-orth, other orthology-based, and domain annotations for comparison purposes between the HO annotated vs. the dark proteome fraction.

#### 3.4 Integration and semantic summarization of GO annotations

Gene Ontology annotations were assembled at the gene level and handled separately for BP, MF, and CC. In the integrated mapping used for RNA-seq analyses, the homology-only GO set was used wherever a gene had an assignment in that aspect. For aspects without a homology assignment, ProtT5 predictions were used, then SeqVec predictions for genes still unannotated; DeepGO+ predictions were used when neither protein language model provided an assignment. Annotation source was recorded for each gene-GO pair. Homology-only, ProtT5-only, and integrated mappings were also retained separately for source-specific enrichment analyses.

To assess the contribution of ProtT5 independently of the other predictors, we constructed a second, two-source mapping. This mapping retained HO assignments and filled an aspect with original ProtT5 predictions only when that gene lacked a homology assignment in the same aspect. We used AnnotationForge::makeOrgPackage [72] to build a separate *C. dipterum* org.Cdipterum.eg.db from the 16,287 reference gene IDs and the resulting gene-GO pairs. GO IDs absent from the installed GO.db [73] were recorded and excluded from the package. The resulting OrgDb contained 111,594 current direct gene-GO pairs and was supplied to rrvgo [74] for BP semantic-similarity analysis. Gene counts were calculated from direct source assignments after removal of redundant parent terms, without counting propagated GO ancestors. This OrgDb was used for semantic summarization (Fig. 3); the RNA-seq enrichment tests used their corresponding source-specific gene-GO mappings.

For the annotation-landscape comparison (Fig. 3) we held fixed the 9,844 genes lacking a Dme-orth annotation in any aspect. We counted distinct genes directly assigned to each BP term under the HO and two-source mappings. Terms present in at least 0.5% of this group under either mapping were eligible. After excluding one obsolete GO ID, 77 terms were grouped by complete-linkage clustering of Wang semantic distance [75] (1 − similarity) at a threshold of 0.5. The term with the highest direct-assignment prevalence in either mapping represented each of the 48 resulting groups. Principal coordinates analysis of the representatives’ semantic distances provided shared positions for their visualization. This procedure summarizes predicted annotation frequencies and semantic relationships; it is separate from the GO enrichment tests described above.

#### 3.5 Performance evaluation for deep learning methods

To estimate each method’s performance, different metrics were used to estimate various aspects. It should be noted that since *C. dipterum* is not a well-annotated organism, we used the GO annotations that UniProt assigned to *C. dipterum* proteins in July 2023 (9,934 genes) as the reference annotations.

##### Information Content

To estimate how general or specific are the terms annotated by the methods (or how deep in the graph the term is). It depends on the number of nodes of a branch where a term is located. This depends on the distance towards the root node and on the number of descendants the node has (the greater, the less informative), plus the probability that this term would appear in an annotated set (a very specific term should appear with less frequency than the more general one, see Supplementary Fig. 1C).

It was calculated using the GoSim package [76] and the formula for calculating IC is:

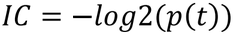

##### “Precision”

In this context we defined an intuitive precision schema as to how well the methods can “guess” the assigned GO term. For this purpose we considered 4 types of precision: a “Hit” will indicate an exact match to the GO term, “Close” would indicate a guess of the child/parent of the precise GO term within the GO graph, “Related” will point to either descendants or ancestors, and “Unrelated” when a GO term is predicted but it is not related to the target GO in the graph. In this way we can measure the degree of precision along predictions (Supplementary Fig. 1D,E). This metric was selected since it would mimic the behaviour of a human curator according to the expertise.

##### Independent test with later UniProt annotations

The current (2026) UniProtKB entries of proteome UP000494165 were retrieved on 3 December 2026 through the UniProt REST API. Genes without any UniProt GO annotation in July 2023, when the predictions were made (6,365 genes; UniProt GO of July 2023, as in Supplementary Fig. 1), but with GO annotations in the current release formed the test set (BP 776, MF 851 and CC 1,243 genes; 164, 225 and 303 of them without HO annotation).

Where one UniProt entry lists several gene models encoding an identical protein (121 entries), its GO terms were assigned to each of those gene models. For each method, every predicted term (final direct assignments, after removal of redundant parent terms) was classified against the new UniProt terms of the same gene and aspect as hit, close, related or unrelated, using the GO graph (GO.db, GO release of 17 January 2024; 22 of the 5,087 GO terms in the current UniProt entries (0.4%) are absent from this release and were ignored). As a chance control, the predicted term sets of each method were shuffled among the test genes. All current GO annotations of this proteome carry the evidence code IEA.

### 4. Gene families analyses

#### 4.1 Homologous gene-family enrichment analysis

To test whether differential expression was concentrated in groups of homologous proteins, we combined the complete multispecies SwiftOrtho APC group assignments with gene-level DESeq2 results. The background comprised all 13,894 *C. dipterum* genes tested by DESeq2, including genes without significant differential expression; APC members absent from this background were classified as untested. We evaluated all 8,097 APC groups containing at least one tested *C. dipterum* gene in seven comparisons: regenerating versus intact control gills at each of three stages, temporal changes within regenerating gills across stages 1-2 and 2-3, and condition-by-stage interactions across those transitions. Stage-specific gene membership required a DESeq2 BH-adjusted *p* < 0.05 and an absolute log₂ fold change > 1. Temporal and interaction membership required adjusted *p* < 0.05 without an additional fold-change cutoff. An interaction tests whether the temporal change differs between regenerating and control gills.

For each group and comparison, we tested over-representation of significant genes using a one-sided Fisher exact test on tested members inside and outside the group. BH correction was applied separately across the 8,097 groups within each comparison; groups with adjusted *p* < 0.05 were considered enriched. A secondary BH correction across all 56,679 group-by-comparison tests was calculated as a more permissive measure and was not used to select the groups displayed in Fig. 5A. We reported tested group size, significant-member count and fraction, effect direction, and adjusted *p-value.* Functional group descriptions were treated as provisional; groups without fly-derived names remained in the scan. APC membership was not forced to be mutually exclusive because some *C. dipterum* gene identifiers occurred in more than one group. APC groups were used because they keep homologous families together, including lineage-specific expansions; additional analysis with OrthoFinder orthogroups is described in Supplementary Note 4, and mostly recapitulates the findings.

#### 4.2 Expression profiling of enriched gene families

We examined the eight APC groups enriched in at least one comparison. For the supplementary eight-group heatmap, DESeq2-normalized counts were transformed as log₂(normalized count + 1), averaged within each of the six condition-stage combinations, and centered and scaled separately for each gene across those six means. Colors therefore compare expression patterns within genes, not absolute abundance between genes. Gene-level significance was displayed for the three stage-specific comparisons, two temporal comparisons within regenerating gills, two condition-by-stage interactions, and two temporal comparisons within intact controls.

For the putative *Yellow/MRJP-like* group 16172, we examined all 73 RNA-seq-tested members across 20 biological samples; seven additional APC-assigned models were untested. Each gene’s transformed expression values were centered and scaled across its 20 samples. Genes were ordered by Ward hierarchical clustering of the six condition-stage mean profiles; clustering was descriptive and did not determine significance. Fig. 5B shows the 13 members with significant early condition-by-stage interactions, followed by two stage 1 differentially expressed comparators without significant early interactions. Its six heatmap cells per gene are condition-stage means of the sample-standardized values. Fig. 5C shows individual biological replicates and condition-stage means of log₂(normalized count + 1) for four early interaction genes and the two comparators. The signed early interaction coefficient represents the difference between temporal log₂ fold changes in regenerating and intact control gills.

#### 4.3 Genomic organization and sequence analysis of the significant families

We retrieved gene coordinates and scaffold lengths from the original scaffold-level CLODIP2 assembly (GCA_902829235.1) for members of the enriched APC groups. We recorded scaffold position, strand, annotated gene span, proximity to scaffold ends, and overlap between models assigned to the same group. Overlapping models and genes near scaffold boundaries were flagged as possible sources of uncertainty in copy-number interpretation.

For the Yellow/MRJP-like (group-16172) analysis, we examined the nine gene models contributing to the strongest ProtT5 GO signals. The longest annotated protein isoform was selected per gene model. Pairwise global amino-acid alignments were computed with Biopython PairwiseAligner [77] using match, mismatch, gap-opening, and gap-extension scores of +2, −1, −8, and −1, respectively. Identity was the number of identical residues divided by the number of paired residues in aligned blocks; gap-only positions were excluded.

To compare assemblies, representative proteins from the original annotation were aligned to proteins from the chromosome-level *C. dipterum* assembly (GCF_949628265.1) using BLASTP [60]. Available genomic sequence extending up to 2 kb on each side of the 13 early interaction loci was compared with the newer assembly using BLASTN; flanks shorter than 200 bp were omitted. Protein hits and flanking-sequence alignments were assessed together as provisional cross-assembly correspondences. Several old gene models shared their best newer-assembly match, and some protein and flank assignments disagreed. Consequently, distinct annotated intervals in the original assembly were treated as distinct coordinates, but neither the SwiftOrtho membership count nor the cross-assembly matches were used to infer an exact number of independent paralogs or a definitive duplication history.

For the Methuselah-like groups 7843 and 16012, all annotated protein isoforms were aligned with BLASTP to the proteins of the chromosome-level assembly (GCF_949628265.1) and located with its annotation; positions in Supplementary Fig. 7 are those of the best match for each gene model. The original CD06903 model joins the Methuselah-like gene with a neighbouring centromere protein S-like gene (99% identity over 135 residues), which explains its UniProt name. Homologues of the group-16012 proteins in other species were searched with BLASTP against NCBI RefSeq proteins of insects, excluding *C. dipterum* (E-value < 10^-10^); pairwise identities among these receptors (Supplementary Fig. 7D) were computed as for the *Yellow/MRJP-like* group. Homologues of the nine GO-driving *Yellow/MRJP-like* proteins were searched in the same way.

#### 4.4 Re-analysis of a previous gill-regeneration dataset

Raw reads of BioProject PRJNA1077402 (15 samples, 34 sequencing runs) [10] were downloaded from ENA and checked against their MD5 checksums. Reads were aligned to the *C. dipterum* genome (GCA_902829235.1) and counted with Rsubread (version 2.24.0) and featureCounts, as for our samples; alignment with STAR followed by featureCounts, as in the original study, gave nearly identical results. Runs were summed per sample, and each group of regenerating gills was compared with its contralateral controls using DESeq2 with only the two groups in the model. Differentially expressed genes were defined as in our analysis (adjusted p < 0.05 and |log2FC| ≥ 1). Overlap between gene sets was tested with one-sided Fisher’s exact tests on the genes tested in both datasets, and the eight gene families enriched in this study were tested with one-sided Fisher’s exact tests and BH correction across the eight families. The published numbers of differentially expressed genes were approached (within ∼10%) only with a model including all samples and a 1.5-fold lfcThreshold test, suggesting that the original analysis applied a fold-change threshold not stated in that study. The condition-by-time interaction was tested with the model used for our data. Functional themes reported in that study were tested as GO biological process terms including their descendants (GO.db) among up- and down-regulated genes, with one-sided Fisher’s exact tests and BH correction, using the UniProt *D. melanogaster* ortholog-based, homology-based and integrated annotations, and separately among genes without a UniProt *D. melanogaster* ortholog-based annotation.

### Statistical analyses

Sample sizes were three or four biological replicates per condition and stage (20 samples; each pooling ∼200 gills from ∼40 nymphs and sequenced on two lanes). Differential expression was tested with DESeq2 negative binomial generalized linear models: two-sided Wald tests for stage-specific contrasts (regenerating vs contralateral control gills; significance at Benjamini-Hochberg (BH)-adjusted p < 0.05 and |log2 fold change| > 1), for temporal contrasts within regenerating gills and for condition-by-stage interaction coefficients (BH-adjusted p < 0.05, no fold-change threshold), and a likelihood ratio test for the overall interaction. GO enrichment used topGO (weight01 algorithm, Fisher’s exact test) with BH correction within each gene set, annotation source and ontology (significance at adjusted p < 0.05; nominal p < 0.01 reported only as exploratory). Gene-family over-representation used one-sided Fisher’s exact tests with BH correction across the 8,097 groups within each comparison. Overlaps with the previous dataset were assessed with Fisher’s exact tests on genes tested in both studies. Exact test statistics, p-values and sample numbers are given in Supplementary Data 1-7.

## Use of AI tools

Code development, analysis checks and text editing were assisted by AI models (Claude, Anthropic; Codex, OpenAI); all outputs were reviewed and verified by the authors, who take full responsibility for the content.

## Data availability

Raw RNA-seq reads have been deposited in the European Nucleotide Archive (ENA) under project accession PRJEB69285. The raw gene count matrix and sample metadata are available in Zenodo (DOI: [DATA DOI]). The per-method gene–GO annotation files used in all analyses, the UniProt snapshot (release 2024_01) and the pfam2go mapping used (Gene Ontology release 2023-06-11) are deposited in the same Zenodo record, so that all downstream results can be reproduced with the analysis code. Source data underlying the figures are provided in Supplementary Data 1-7.

## Code availability

All code used for the analyses, with instructions to regenerate every computed result from the deposited data, is available at GitHub (https://github.com/cbbio/cloeonreg).

## Supporting information

AllSupplemental

## Acknowledgements

We thank the CABD Fish facility, the CABD Genomics platform, Genoveva Guerrero, and Tomás Navarro for critically reading the manuscript. This project has been funded by Predoctoral Research Contract PGC2018-093704-B-I0 to PM.B, Grants P20_00041 (Junta de Andalucía, Spain) and PID2024-161591NB-I00 and PID2024-162736OB-I00 (both funded by MICIU/AEI/10.13039/501100011033 and FEDER, UE) to FC and AR, respectively. A.M.R. acknowledges funding from the OSCARS project, which has received funding from the European Commission’s Horizon Europe Research and Innovation programme under grant agreement No. 101129751. In addition, FC and AR acknowledge support from institutional grants MDM-2016-0687 and CEX2021-001201-M (MINECO/MICIN, AEI, Spain). AR acknowledges Anthropic for access to frontier models.

## Author contributions

P.M.-B. performed the experiments, wrote the code and generated figures. IC wrote the code, generated figures and interpreted data. CMB interpreted data. IB wrote the code. F.C. conceived and supervised the study and wrote the manuscript and interpreted data. A.M.R. conceived, supervised and wrote the manuscript, generated code and figures and interpreted data.

## References

1. Birnbaum, K. D. & Sánchez Alvarado, A. Slicing across Kingdoms: Regeneration in Plants and Animals. Cell 132, 697–710 (2008).

2. Sánchez Alvarado, A. & Yamanaka, S. Rethinking Differentiation: Stem Cells, Regeneration, and Plasticity. Cell 157, 110–119 (2014).

3. MacCord, K. & Maienschein, J. Understanding regeneration at different scales. eLife 8, e46569 (2019).

4. Fox, D. T., Cohen, E. & Smith-Bolton, R. Model systems for regeneration: Drosophila. Development 147, dev173781 (2020).

5. Maruzzo, D., Bonato, L., Brena, C., Fusco, G. & Minelli, A. Appendage loss and regeneration in arthropods. in Crustacean Issues 215–245 (CRC Press, 2005).

6. Parle, E., Dirks, J.-H. & Taylor, D. Damage, repair and regeneration in insect cuticle: The story so far, and possibilities for the future. Arthropod Struct. Dev. 46, 49–55 (2017).

7. Bando, T. et al. Regulation of leg size and shape by the Dachsous/Fat signalling pathway during regeneration. Development 136, 2235–2245 (2009).

8. Zhou, H. et al. JAK/STAT signaling regulates the Harmonia axyridis leg regeneration by coordinating cell proliferation. Dev. Biol. 483, 98–106 (2022).

9. Almudi, I. et al. Establishment of the mayfly Cloeon dipterum as a new model system to investigate insect evolution. EvoDevo 10, 6 (2019).

10. Martin-Blanco, C. A. et al. Gill regeneration in the mayfly Cloeon uncovers new molecular pathways in insect regeneration. Open Biol. 14, 240118 (2024).

11. Emms, D. M. & Kelly, S. OrthoFinder: phylogenetic orthology inference for comparative genomics. Genome Biol. 20, 238 (2019).

12. Barrios-Núñez, I., et al. Decoding functional proteome information in model organisms using protein language models. NAR Genom. Bioinform. 6, lqae078 (2024).

13. Martínez-Redondo, G. I. et al. FANTASIA leverages language models to decode the functional dark proteome across the animal tree of life. *Commun*. Biol. 8, 1227 (2025).

14. Almudi, I. et al. Genomic adaptations to aquatic and aerial life in mayflies and the origin of insect wings. Nat. Commun. 11, 2631 (2020).

15. The UniProt Consortium. UniProt: the Universal Protein Knowledgebase in 2025. Nucleic Acids Res. 53, D609–D617 (2025).

16. Ashburner, M. et al. Gene Ontology: tool for the unification of biology. Nat. Genet. 25, 25–29 (2000).

17. The Gene Ontology Consortium et al. The Gene Ontology knowledgebase in 2023. Genetics 224, iyad031 (2023).

18. Hu, X. & Friedberg, I. SwiftOrtho: A fast, memory-efficient, multiple genome orthology classifier. GigaScience 8, giz118 (2019).

19. Eddy, S. R. Accelerated Profile HMM Searches. PLoS Comput. Biol. 7, e1002195 (2011).

20. Sun, Y. et al. Lic regulates JNK-mediated cell death in Drosophila. Cell Prolif. 52, e12593 (2019).

21. Lee, J. H. et al. Sestrin as a Feedback Inhibitor of TOR That Prevents Age-Related Pathologies. Science 327, 1223–1228 (2010).

22. Valencia-Expósito, A., Gómez-Lamarca, M. J., Widmann, T. J. & Martín-Bermudo, M. D. Integrins Cooperate With the EGFR/Ras Pathway to Preserve Epithelia Survival and Architecture in Development and Oncogenesis. Front. Cell Dev. Biol. 10, 892691 (2022).

23. Yoshida, K. & Hayashi, S. Epidermal growth factor receptor signaling protects epithelia from morphogenetic instability and tissue damage in Drosophila. Development 150, dev201231 (2023).

24. Schneider, J. & Imler, J.-L. Sensing and signalling viral infection in Drosophila. Dev. Comp. Immunol. 117, 103985 (2021).

25. Takemura, M. et al. Drosophila MOV10 regulates the termination of midgut regeneration. Genetics 218, iyab031 (2021).

26. Tian, Y. & Smith-Bolton, R. K. Regulation of growth and cell fate during tissue regeneration by the two SWI/SNF chromatin-remodeling complexes of Drosophila. Genetics 217, iyaa028 (2021).

27. Harris, R. E., Stinchfield, M. J., Nystrom, S. L., McKay, D. J. & Hariharan, I. K. Damage-responsive, maturity-silenced enhancers regulate multiple genes that direct regeneration in Drosophila. eLife 9, e58305 (2020).

28. Sun, Z., Inagaki, S., Miyoshi, K., Saito, K. & Hayashi, S. Osiris gene family defines the cuticle nanopatterns of Drosophila. Genetics 227, iyae065 (2024).

29. de Mendoza, A., Jones, J. W. & Friedrich, M. Methuselah/Methuselah-like G protein-coupled receptors constitute an ancient metazoan gene family. Sci. Rep. 6, 21801 (2016).

30. Friedrich, M. & Jones, J. W. Gene Ages, Nomenclatures, and Functional Diversification of the Methuselah/Methuselah-Like GPCR Family in Drosophila and Tribolium. J. Exp. Zool. B Mol. Dev. Evol. 326, 453–463 (2016).

31. Wenemoser, D., Lapan, S. W., Wilkinson, A. W., Bell, G. W. & Reddien, P. W. A molecular wound response program associated with regeneration initiation in planarians. Genes Dev. 26, 988–1002 (2012).

32. Li, F. et al. Apoptotic Cells Activate the “Phoenix Rising” Pathway to Promote Wound Healing and Tissue Regeneration. Sci. Signal. 3, ra13 (2010).

33. Kyritsis, N. et al. Acute Inflammation Initiates the Regenerative Response in the Adult Zebrafish Brain. Science 338, 1353–1356 (2012).

34. Godwin, J. W., Pinto, A. R. & Rosenthal, N. A. Macrophages are required for adult salamander limb regeneration. Proc. Natl Acad. Sci. USA 110, 9415–9420 (2013).

35. Santabárbara-Ruiz, P. et al. ROS-Induced JNK and p38 Signaling Is Required for Unpaired Cytokine Activation during Drosophila Regeneration. PLoS Genet. 11, e1005595 (2015).

36. Mescher, A. L., Neff, A. W. & King, M. W. Inflammation and immunity in organ regeneration. Dev. Comp. Immunol. 66, 98–110 (2017).

37. Bosch, M., Serras, F., Martín-Blanco, E. & Baguñà, J. JNK signaling pathway required for wound healing in regenerating Drosophila wing imaginal discs. Dev. Biol. 280, 73–86 (2005).

38. Bergantiños, C., Corominas, M. & Serras, F. Cell death-induced regeneration in wing imaginal discs requires JNK signalling. Development 137, 1169–1179 (2010).

39. Martin-Blanco, E. et al. puckered encodes a phosphatase that mediates a feedback loop regulating JNK activity during dorsal closure in Drosophila. Genes Dev. 12, 557–570 (1998).

40. Stevens, L. J. & Page-McCaw, A. A secreted MMP is required for reepithelialization during wound healing. Mol. Biol. Cell 23, 1068–1079 (2012).

41. Wu, Y. et al. A Blood-Borne PDGF/VEGF-like Ligand Initiates Wound-Induced Epidermal Cell Migration in Drosophila Larvae. Curr. Biol. 19, 1473–1477 (2009).

42. Brückner, K. et al. The PDGF/VEGF Receptor Controls Blood Cell Survival in Drosophila. Dev. Cell 7, 73–84 (2004).

43. Lemaitre, B. & Hoffmann, J. The Host Defense of Drosophila melanogaster. Annu. Rev. Immunol. 25, 697–743 (2007).

44. Honegger, B. et al. Imp-L2, a putative homolog of vertebrate IGF-binding protein 7, counteracts insulin signaling in Drosophila and is essential for starvation resistance. J. Biol. 7, 10 (2008).

45. Katsuyama, T., Comoglio, F., Seimiya, M., Cabuy, E. & Paro, R. During Drosophila disc regeneration, JAK/STAT coordinates cell proliferation with Dilp8-mediated developmental delay. Proc. Natl Acad. Sci. USA 112, E2327–E2336 (2015).

46. La Fortezza, M. et al. JAK/STAT signalling mediates cell survival in response to tissue stress. Development 143, 2907–2919 (2016).

47. Smith-Bolton, R. K., Worley, M. I., Kanda, H. & Hariharan, I. K. Regenerative Growth in Drosophila Imaginal Discs Is Regulated by Wingless and Myc. Dev. Cell 16, 797–809 (2009).

48. Garelli, A., Gontijo, A. M., Miguela, V., Caparros, E. & Dominguez, M. Imaginal Discs Secrete Insulin-Like Peptide 8 to Mediate Plasticity of Growth and Maturation. Science 336, 579–582 (2012).

49. Colombani, J., Andersen, D. S. & Léopold, P. Secreted Peptide Dilp8 Coordinates Drosophila Tissue Growth with Developmental Timing. Science 336, 582–585 (2012).

50. King-Jones, K. & Thummel, C. S. Nuclear receptors — a perspective from Drosophila. Nat. Rev. Genet. 6, 311–323 (2005).

51. Harris, R. E., Setiawan, L., Saul, J. & Hariharan, I. K. Localized epigenetic silencing of a damage-activated WNT enhancer limits regeneration in mature Drosophila imaginal discs. eLife 5, e11588 (2016).

52. Vizcaya-Molina, E. et al. Damage-responsive elements in Drosophila regeneration. Genome Res. 28, 1852–1866 (2018).

53. Ferguson, L. C., Green, J., Surridge, A. & Jiggins, C. D. Evolution of the Insect Yellow Gene Family. Mol. Biol. Evol. 28, 257–272 (2011).

54. Fakhouri, M. et al. Minor proteins and enzymes of the Drosophila eggshell matrix. Dev. Biol. 293, 127–141 (2006).

55. Noh, M. Y., Kramer, K. J., Muthukrishnan, S. & Arakane, Y. Ovariole-specific Yellow-g and Yellow-g2 proteins are required for fecundity and egg chorion rigidity in the red flour beetle, Tribolium castaneum. Insect Biochem. Mol. Biol. 159, 103984 (2023).

56. O’Connor, J. T. et al. Proteolytic activation of Growth-blocking peptides triggers calcium responses through the GPCR Mthl10 during epithelial wound detection. Dev. Cell 56, 2160–2175.e5 (2021).

57. Han, I. S. et al. After wounding, a G-protein coupled receptor promotes the restoration of tension in epithelial cells. Mol. Biol. Cell 35, ar66 (2024).

58. Banegas, B. P., Casset, M. A., Silvera, A. & Rocha, L. Mouthpart morphology and food habits of a Pampean population of Cloeon dipterum (Linnaeus, 1761) (Ephemeroptera: Baetidae). Ann. Limnol. Int. J. Limnol. 56, 21 (2020).

59. Love, M. I., Huber, W. & Anders, S. Moderated estimation of fold change and dispersion for RNA-seq data with DESeq2. Genome Biol. 15, 550 (2014).

60. Camacho, C., et al. BLAST+: architecture and applications. BMC Bioinformatics 10, 421 (2009).

61. Alexa, A., Rahnenführer, J. & Lengauer, T. Improved scoring of functional groups from gene expression data by decorrelating GO graph structure. Bioinformatics 22, 1600–1607 (2006).

62. Grote, S. GOfuncR: gene ontology enrichment using FUNC. Bioconductor R package 10.18129/B9.bioc.GOfuncR (2024).

63. Buchfink, B., Reuter, K. & Drost, H.-G. Sensitive protein alignments at tree-of-life scale using DIAMOND. Nat. Methods 18, 366–368 (2021).

64. Price, M. N., Dehal, P. S. & Arkin, A. P. FastTree 2 – Approximately Maximum-Likelihood Trees for Large Alignments. PLoS ONE 5, e9490 (2010).

65. Mistry, J. et al. Pfam: The protein families database in 2021. Nucleic Acids Res. 49, D412–D419 (2021).

66. Kulmanov, M., Khan, M. A. & Hoehndorf, R. DeepGO: predicting protein functions from sequence and interactions using a deep ontology-aware classifier. Bioinformatics 34, 660–668 (2018).

67. Kulmanov, M. & Hoehndorf, R. DeepGO+: improved protein function prediction from sequence. Bioinformatics 36, 422–429 (2020).

68. Elnaggar, A. et al. ProtTrans: Toward Understanding the Language of Life Through Self-Supervised Learning. IEEE Trans. Pattern Anal. Mach. Intell. 44, 7112–7127 (2022).

69. Heinzinger, M. et al. Modeling aspects of the language of life through transfer-learning protein sequences. BMC Bioinformatics 20, 723 (2019).

70. Dallago, C., et al. Learned Embeddings from Deep Learning to Visualize and Predict Protein Sets. Curr. Protoc. 1, e113 (2021).

71. Littmann, M., Heinzinger, M., Dallago, C., Olenyi, T. & Rost, B. Embeddings from deep learning transfer GO annotations beyond homology. Sci. Rep. 11, 1160 (2021).

72. Carlson, M. & Pagès, H. AnnotationForge: tools for building SQLite-based annotation data packages. Bioconductor R package 10.18129/B9.bioc.AnnotationForge (2024).

73. Carlson, M. GO.db: a set of annotation maps describing the entire Gene Ontology. Bioconductor R package version 3.19.1 10.18129/B9.bioc.GO.db (2024).

74. Sayols, S. rrvgo: a Bioconductor package for interpreting lists of Gene Ontology terms. microPubl. Biol. 2023, 10.17912/micropub.biology.000811 (2023).

75. Wang, J. Z., Du, Z., Payattakool, R., Yu, P. S. & Chen, C.-F. A new method to measure the semantic similarity of GO terms. Bioinformatics 23, 1274–1281 (2007).

76. Fröhlich, H., Speer, N., Poustka, A. & Beißbarth, T. GOSim – an R-package for computation of information theoretic GO similarities between terms and gene products. BMC Bioinformatics 8, 166 (2007).

77. Cock, P. J. A. et al. Biopython: freely available Python tools for computational molecular biology and bioinformatics. Bioinformatics 25, 1422–1423 (2009).

