## Supplementary material for "Protein language models and early sampling reveal lineage-specific gene families in mayfly gill regeneration": AllSupplemental

for

1- CABD (CSIC/Universidad Pablo de Olavide/Junta de Andalucía), 41089 Dos Hermanas, Seville, Spain.

2- Present Address: Institut Jacques Monod. 15 rue Hélène Brion 75013, Paris, France.

*Corresponding authors: fcasfer@upo.es, a.rojas.m@csic.es


##### Contents


Supplementary Figures 1-10

Supplementary Note 1. Comparison of the annotation methods with UniProt annotations

Supplementary Note 2. Agreement between homology-based and ProtT5 annotation and enrichment (Supplementary Table 1)

Supplementary Note 3. Functional themes of the early wound response and of the temporal transitions

Supplementary Note 4. Gene-family enrichment with OrthoFinder orthogroups (Supplementary Table 2)

Supplementary Note 5. Comparison with the previous gill-regeneration dataset

Descriptions of Supplementary Data 1-7 (provided as separate Excel files in )

Data and code availability

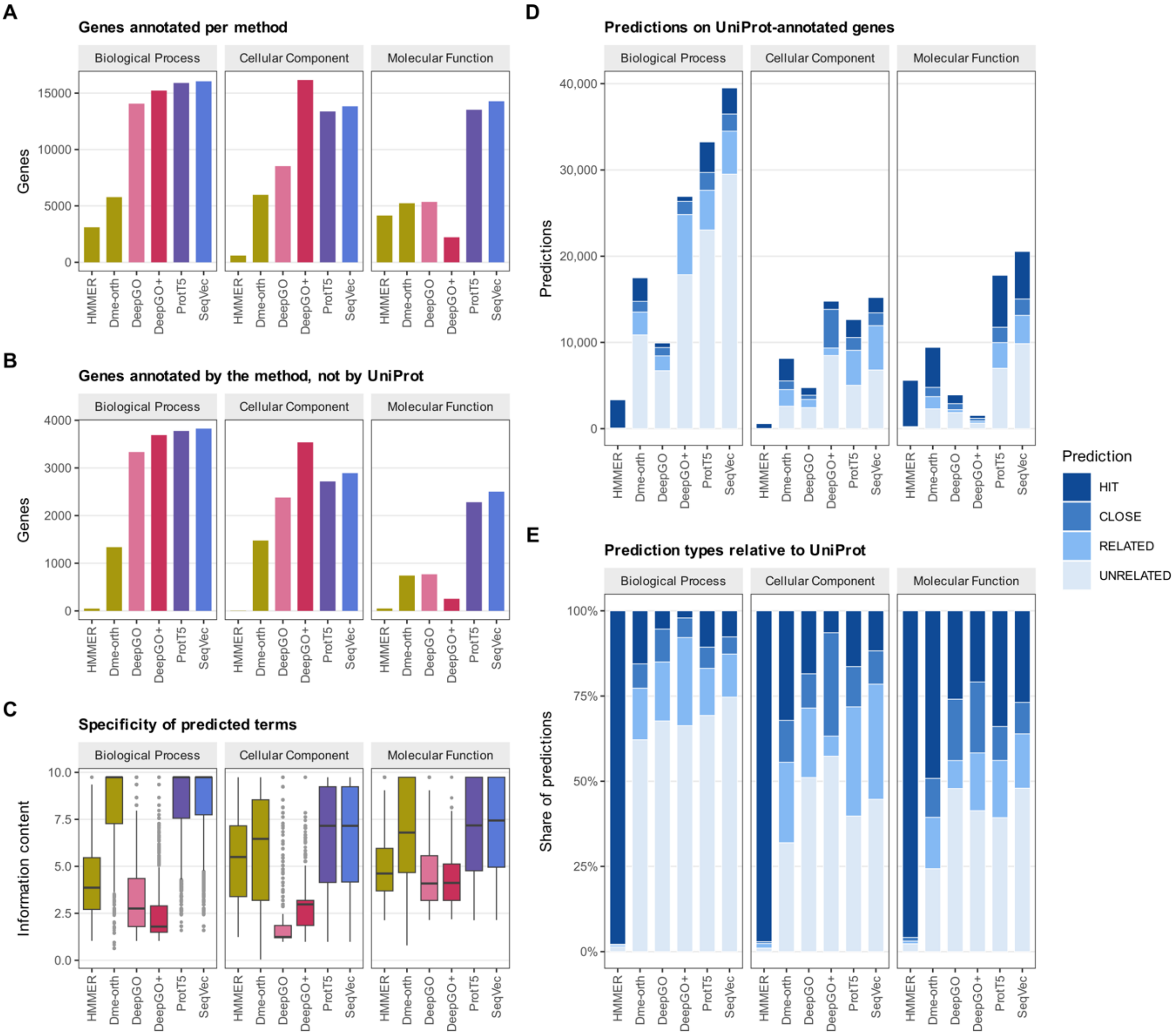



**Supplementary Figure 1.** Annotation of *C. dipterum* genes by each method, compared with the GO annotations that UniProt assigned to *C. dipterum* proteins in July 2023 (9,934 genes). **A** Genes with at least one predicted GO term, per method and ontology (16,287 genes in total). The language models (ProtT5, SeqVec) and the other deep-learning predictors (DeepGO, DeepGO+) annotate most genes; the deep-learning predictors are inconsistent across ontologies, and HMMER covers few genes. **B** Genes annotated by the method in an ontology in which UniProt does not annotate them (among UniProt-annotated genes). **C** Information content (IC) of the predicted terms, computed from the July 2023 *C. dipterum* UniProt annotation; low values indicate general terms near the root of the GO graph and high values specific terms. DeepGO and DeepGO+ predict general terms (median IC 1.8-2.8 in BP), whereas ProtT5, SeqVec and the Dme-orth annotation predict specific terms (median 9.7); in MF and CC, ProtT5 and SeqVec have the highest medians (7.2-7.4 and 7.2). **D, E)** Relationship of each prediction on UniProt-annotated genes to that gene’s UniProt terms, as counts **(D)** and proportions **(E)**: Hit (the same term), Close (a direct parent or child), Related (another ancestor or descendant) or Unrelated (elsewhere in the graph). Methods: Dme-orth, UniProt *D. melanogaster* ortholog-based annotation (GO terms of *D. melanogaster* UniProt entries transferred to their *C. dipterum* reciprocal best hits; the reference annotation used in the analyses); HMMER/Pfam with pfam2go, whose near-complete agreement largely reflects UniProt’s own use of InterPro/Pfam; ProtT5; SeqVec; DeepGO; and DeepGO+. Bar and box colours follow Fig. 2B (homology-based methods, HMMER and Dme-orth, in olive). Predicted terms are the final direct assignments of each method after removal of redundant parent terms (is_a/part_of relations only; GO.db 3.19.1); UniProt reference terms are used as listed. Computed at gene level with the evaluation of Barrios-Núñez et al. (https://doi.org/10.1093/nargab/lqae078, 2024).

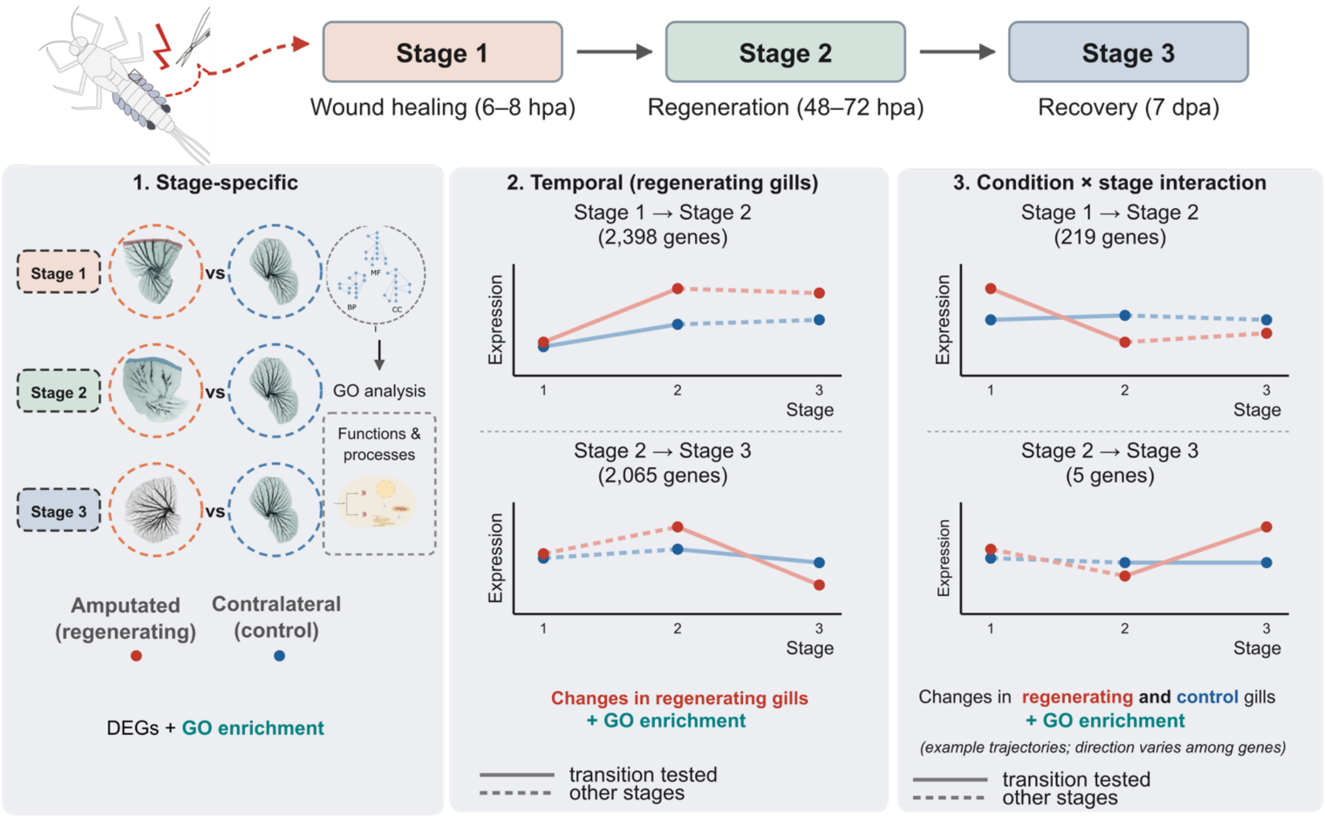



**Supplementary Figure 2.** Overview of the three DESeq2 comparison strategies used to characterize gene expression dynamics during gill regeneration across the three stages: wound healing (Stage 1), regeneration (Stage 2), and recovery (Stage 3). (1) Stage-specific comparisons identified differentially expressed genes (DEGs) between regenerating and contralateral control gills at each stage independently. (2) Temporal comparisons within regenerating gills identified genes whose expression changed between consecutive stages in amputated gills (adjusted $p < 0.05$; 2,398 genes from Stage 1 to 2 and 2,065 from Stage 2 to 3), whether or not similar changes occurred in controls. (3) Interaction contrast analyses evaluated differences in expression trajectories between regenerating and control gills without imposing a basal reference order, identifying genes showing distinct treatment-versus-control temporal patterns (219 genes from Stage 1 to 2 and 5 from Stage 2 to 3). Red lines represent trajectories in regenerating gills and blue lines trajectories in control gills; solid segments mark the transition tested and dashed segments the other stages. Trajectories are illustrative: the direction of change varies among genes. The gene sets from all three strategies were tested for Gene Ontology (GO) enrichment (biological process; homology-based, ProtT5 and integrated annotations) to identify associated biological functions and processes (Supplementary Data 4).

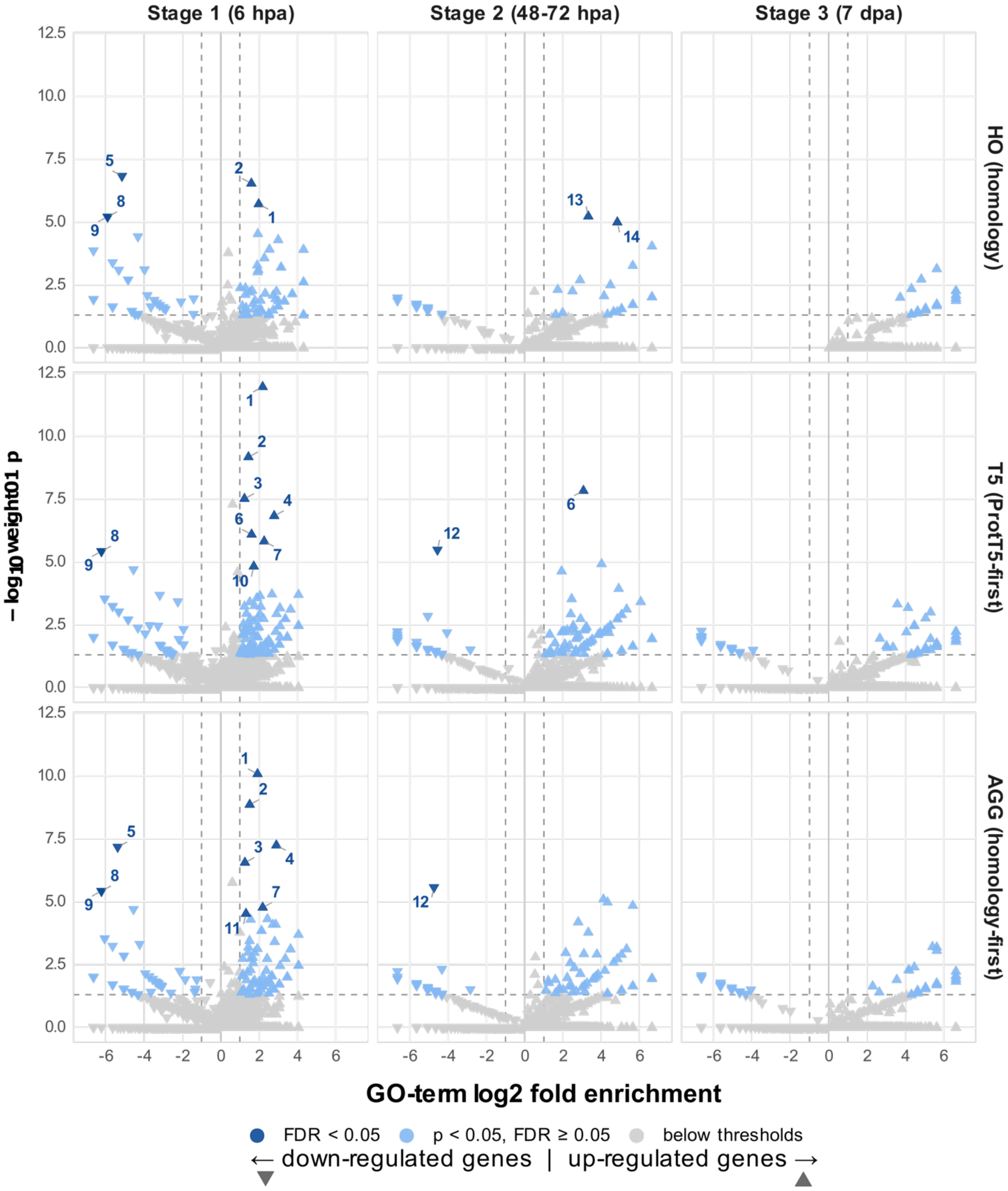



**Supplementary Figure 3.** GO enrichment of stage-specific differentially expressed genes. Each point is a BP term over-represented among the up-regulated (upward triangles, right) or down-regulated (downward triangles, left) genes of a stage (regenerating vs contralateral control gills; adjusted $p < 0.05$ and $|log2FC| >= 1$), tested with topGO (weight01 algorithm, Fisher’s exact test) against the 13,894 DESeq2-tested genes annotated in each mapping. Columns, regeneration stage; rows, annotation source (HO, homology only; T5, ProtT5-first; AGG, homology-first aggregate). X axis, log2 fold enrichment of the term (observed / expected genes), plotted to the right for up-regulated and to the left for down-regulated genes; it is not a gene-level fold change. Y axis, -log10 weight01 p. Dashed lines mark two-fold enrichment ($|x| = 1$) and $p = 0.05$; terms inside these thresholds are grey. Outside them, dark blue terms have FDR $< 0.05$ and are numbered (key below the plot); light blue terms have $p < 0.05$ but FDR $>= 0.05$. Three FDR-significant terms with less than two-fold enrichment (cell surface receptor signaling, T5 and AGG; positive regulation of kinase activity, T5) fall inside the threshold and are grey. FDR $< 0.05$ terms: 1 neuropeptide signaling pathway; 2 G protein-coupled receptor signaling pathway; 3 positive regulation of MAPK cascade; 4 peptidyl-tyrosine autophosphorylation; 5 positive regulation of nematode male tail tip morphogenesis; 6 negative regulation of endopeptidase activity; 7 positive regulation of axon regeneration; 8 histidine catabolic process to glutamate and formamide; 9 histidine catabolic process to glutamate and formate; 10 killing of cells of another organism; 11 positive regulation of kinase activity; 12 perturbation by virus of host immune response; 13 protein dephosphorylation; 14 negative regulation of cysteine-type endopeptidase activity. Values are in Supplementary Data 4.

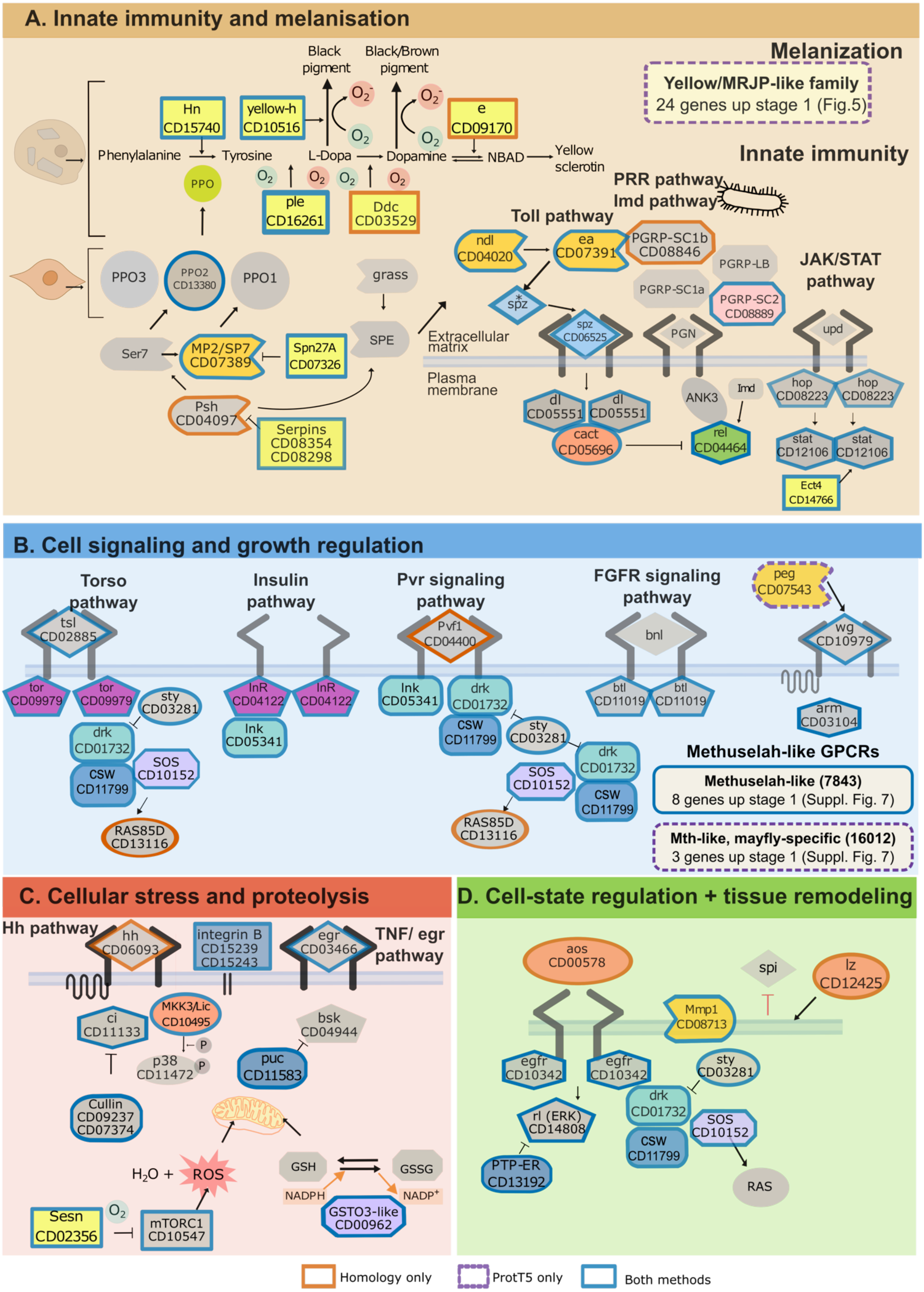

A. Innate immunity and melanisation
Melanization
Yellow/MRJP-like family
24 genes up stage 1 (Fig.5)
Black pigment
Black/Brown pigment
Hn CD15740
yellow-h CD10516
e CD09170
$O_2^-$
$O_2$
$O_2^-$
$O_2$
Phenylalanine
Tyrosine
L-Dopa
Dopamine
NBAD
Yellow sclerotin
PPO
$O_2$
$O_2$
$O_2$
$O_2$
ple CD16261
Ddc CD03529
PPO3
PPO2 CD13380
PPO1
grass
SPE
Ser7
MP2/SP7 CD07389
Spn27A CD07326
Psh CD04097
Serpins CD08354 CD08298
Innate immunity
PRR pathway
Imd pathway
Toll pathway
JAK/STAT pathway
ndl CD04020
ea CD07391
PGRP-SC1b CD08846
PGRP-LB
PGRP-SC1a
PGRP-SC2 CD08889
spz*
spz CD06525
PGN
upd
Extracellular matrix
Plasma membrane
dl CD05551
dl CD05551
cact CD05696
ANK3
Imd
rel CD04464
hop CD08223
hop CD08223
stat CD12106
stat CD12106
Ect4 CD14766
B. Cell signaling and growth regulation
Torso pathway
tsl CD02885
tor CD09979
tor CD09979
sty CD03281
drk CD01732
CSW CD11799
SOS CD10152
RAS85D CD13116
Insulin pathway
InR CD04122
InR CD04122
lnk CD05341
Pvr signaling pathway
Pvf1 CD04400
lnk CD05341
drk CD01732
CSW CD11799
sty CD03281
drk CD01732
SOS CD10152
CSW CD11799
RAS85D CD13116
FGFR signaling pathway
bnl
btl CD11019
btl CD11019
peg CD07543
wg CD10979
arm CD03104
Methuselah-like GPCRs
Methuselah-like (7843)
8 genes up stage 1 (Suppl. Fig. 7)
Mth-like, mayfly-specific (16012)
3 genes up stage 1 (Suppl. Fig. 7)
C. Cellular stress and proteolysis
Hh pathway
hh CD06093
integrin B CD15239 CD15243
egr CD03466
TNF/ egr pathway
ci CD11133
MKK3/Lic CD10495
P
p38 CD11472
P
bsk CD04944
puc CD11583
Cullin CD09237 CD07374
$H_2O$ +
ROS
GSH
GSSG
NADPH
$NADP^+$
GSTO3-like CD00962
Sesn CD02356
$O_2$
mTORC1 CD10547
D. Cell-state regulation + tissue remodeling
aos CD00578
spi
lz CD12425
Mmp1 CD08713
egfr CD10342
egfr CD10342
sty CD03281
drk CD01732
rl (ERK) CD14808
SOS CD10152
CSW CD11799
PTP-ER CD13192
RAS
Homology only
ProtT5 only
Both methods

**Supplementary Figure 4. Early wound-response pathways in regenerating *C. dipterum* gills.** Schematic of *D. melanogaster* pathways showing the *C. dipterum* genes up-regulated in regenerating relative to contralateral control gills at stage 1 (6-8 hpa; adjusted $p < 0.05$ and $|log2FC| \geq 1$), grouped into four functional blocks: (A) innate immunity and melanisation, (B) cell signaling and growth regulation, (C) cellular stress and proteolysis, and (D) cell-state regulation and tissue remodeling. Each *C. dipterum* gene (CD identifier) is placed. is placed according to its *D. melanogaster* ortholog; names ending in "-like" indicate orthology supported by only one of two methods (reciprocal best hits or two-way BLASTP) or membership of an expanded family. For genes differentially expressed at stage 1, box outlines show which annotation assigns the function shown (key, right of B): homology-based annotation only (HO; orange, solid), ProtT5-based annotation only (ProtT5; purple, dashed) or both methods (H+T; blue, solid). Grey outlines mark components whose *C. dipterum* ortholog (CD identifier shown) is annotated but not differentially expressed at stage 1; components without an identified ortholog are drawn without outline or identifier. The dashed purple box marks the Yellow/MRJP-like family (SwiftOrtho group 16172), highlighted through ProtT5-based annotation, 24 of whose members were up-regulated at stage 1 (Fig. 5); they lack one-to-one *D. melanogaster* orthologs, so their position in the pathway is not defined. The canonical yellow-h-like gene CD10516 belongs to a different group. Two boxes in B mark the Methuselah-like G protein-coupled receptors up-regulated at stage 1, which also lack one-to-one *D.melanogaster* orthologs: the conserved group 7843 (eight genes; receptor activity assigned by both annotation methods) and the mayfly-specific group 16012 (three genes; ProtT5 only) (Supplementary Fig. 7). Context components include those of the JAK/STAT (upd, hop, Stat), Wingless, Hedgehog and TNF/Egr-JNK (egr, bsk) pathways; those detected in *C. dipterum* (e.g. Stat92E, hop, wg, hh and bsk) were not differentially expressed between regenerating and control gills at any stage (Supplementary Data 1 (Table 1.5)). Enrichment support (Supplementary Data 4): all genes shown belong to stage-1 GO terms enriched at nominal weight01 $p < 0.01$. Associations reaching FDR $< 0.05$ are the serpins in A (negative regulation of endopeptidase activity; T5 annotation set) and the receptor-signaling components in B-D (torso-, Drk-, InR-, Lnk-, Pvf1- and Lic-like; positive regulation of the MAPK cascade or cell-surface receptor signaling; T5 and AGG annotation sets). The other associations, including melanisation, are exploratory. The strongest FDR-supported stage-1 signal, neuropeptide and G protein-coupled receptor signaling, is represented only by these Methuselah-like receptor groups. Pathway connections follow *D. melanogaster*; their activity in regenerating gills remains to be tested. Additional themes are shown in Supplementary Fig. 5.

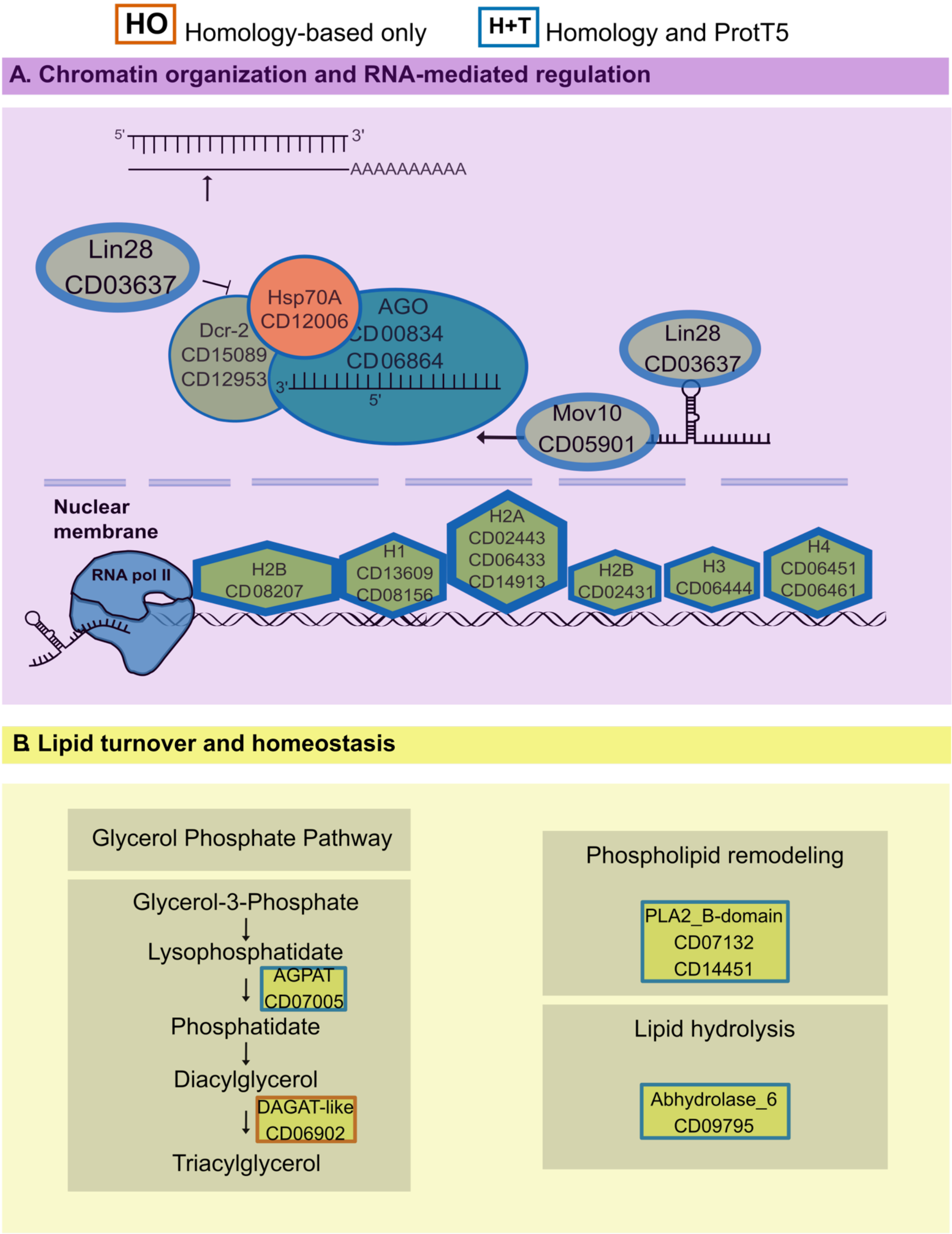


**Supplementary Figure 5. Additional functional themes among genes up-regulated at stage 1.**

A) Chromatin organization and RNA-mediated regulation. B) Lipid turnover and homeostasis. All genes shown (CD identifiers) are up-regulated in regenerating relative to contralateral control gills at stage 1 (adjusted $p < 0.05$ and $|log2FC| \geq 1$). Box outlines as in Supplementary Fig. 4: homology-based only (orange, solid), ProtT5-based only (purple, dashed) or both (blue, solid). The chromatin theme was recovered with all three annotation sets (nucleosome: FDR $< 0.05$ with the homology-based and integrated annotations); the lipid theme only with ProtT5, at nominal weight01 $p < 0.01$ (exploratory; Supplementary Data 4). They complement the four blocks of the early wound response shown in Supplementary Fig. 4.

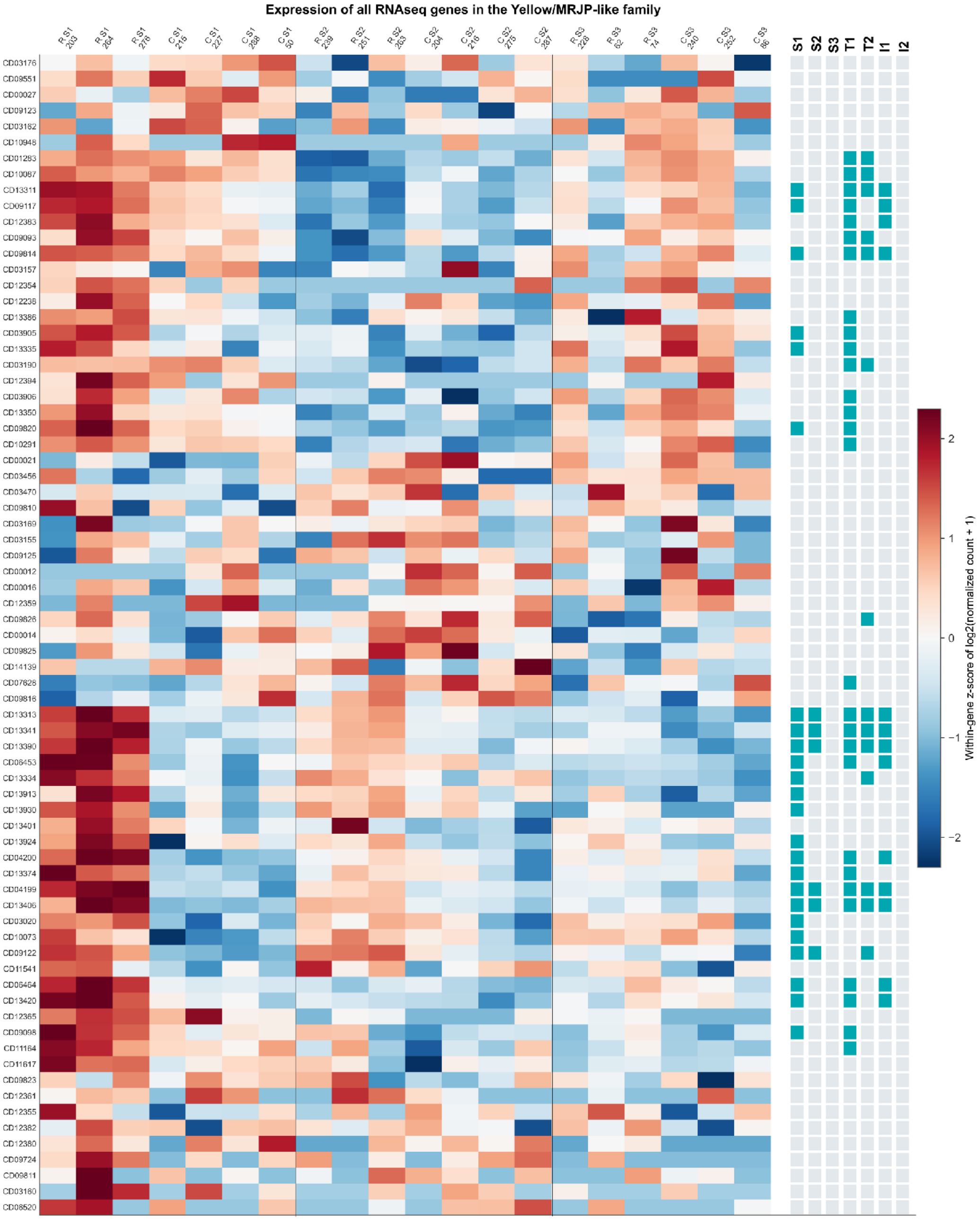


**Supplementary Figure 6. Expression of all RNA-seq-tested genes in the Yellow/ MRJP-like family.** The heatmap shows 73 group members across 20 biological samples. For each gene, $\log_2$(DESeq2-normalized count + 1) was centered and scaled across samples; Heatmap colours show each gene’s expression relative to its own average across the 20 samples; they do not compare expression abundance between different genes. Significance strips indicate stage-specific differential expression (S1-S3), changes between stages within regenerating gills (T1-T2), and condition-by-stage interactions (I1-I2). R and C denote regenerating and intact control gills. Rows follow the descriptive clustering of the six condition-stage means. Seven of the 80 group-assigned gene models were not tested by DESeq2 and are absent. Numbers in the columns indicate the biological sample identifier (UDI library sample).

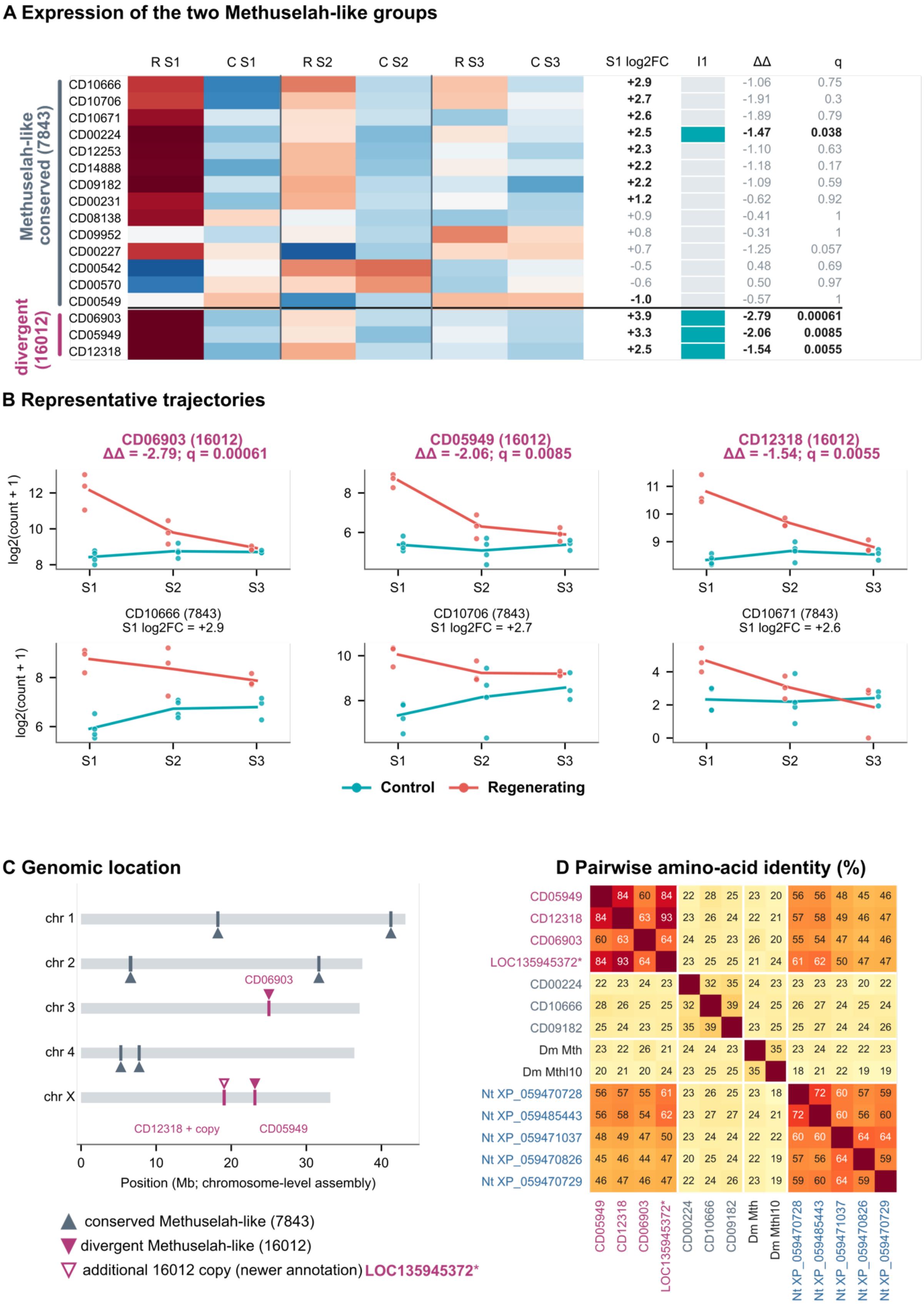



| | CD05949 | CD12318 | CD06903 | LOC135945372* | CD00224 | CD10666 | CD09182 | Dm Mth | Dm Mthl10 | Nt XP_059470728 | Nt XP_059485443 | Nt XP_059471037 | Nt XP_059470826 | Nt XP_059470729 |
|---|---|---|---|---|---|---|---|---|---|---|---|---|---|---|
| CD05949 | | 84 | 60 | 84 | 22 | 28 | 25 | 23 | 20 | 56 | 56 | 48 | 45 | 46 |
| CD12318 | 84 | | 63 | 93 | 23 | 26 | 24 | 22 | 21 | 57 | 58 | 49 | 46 | 47 |
| CD06903 | 60 | 63 | | 64 | 24 | 25 | 23 | 26 | 20 | 55 | 54 | 47 | 44 | 46 |
| LOC135945372* | 84 | 93 | 64 | | 23 | 25 | 25 | 21 | 24 | 61 | 62 | 50 | 47 | 47 |
| CD00224 | 22 | 23 | 24 | 23 | | 32 | 35 | 24 | 23 | 23 | 23 | 23 | 20 | 22 |
| CD10666 | 28 | 26 | 25 | 25 | 32 | | 39 | 24 | 25 | 26 | 27 | 24 | 25 | 24 |
| CD09182 | 25 | 24 | 23 | 25 | 35 | 39 | | 23 | 25 | 25 | 27 | 24 | 24 | 26 |
| Dm Mth | 23 | 22 | 26 | 21 | 24 | 24 | 23 | | 35 | 23 | 24 | 22 | 22 | 23 |
| Dm Mthl10 | 20 | 21 | 20 | 24 | 23 | 25 | 25 | 35 | | 18 | 21 | 22 | 19 | 19 |
| Nt XP_059470728 | 56 | 57 | 55 | 61 | 23 | 26 | 25 | 23 | 18 | | 72 | 60 | 57 | 59 |
| Nt XP_059485443 | 56 | 58 | 54 | 62 | 23 | 27 | 27 | 24 | 21 | 72 | | 60 | 56 | 60 |
| Nt XP_059471037 | 48 | 49 | 47 | 50 | 23 | 24 | 24 | 22 | 22 | 60 | 60 | | 64 | 64 |
| Nt XP_059470826 | 45 | 46 | 44 | 47 | 20 | 25 | 24 | 22 | 19 | 57 | 56 | 64 | | 59 |
| Nt XP_059470729 | 46 | 47 | 46 | 47 | 22 | 24 | 26 | 23 | 19 | 59 | 60 | 64 | 59 | |

**Supplementary Figure 7.** Two Methuselah-like gene groups in the early response to amputation. **(A)** Expression of the conserved Methuselah-like group 7843 (14 genes) and the divergent group 16012 (three genes). Heatmap: group means of within-gene standardised log2(normalised count + 1) in regenerating (R) and contralateral control (C) gills at stages 1–3. Columns on the right: stage 1 log2 fold change (bold, differentially expressed at adjusted $p < 0.05$ and $|\text{log2FC}| \geq 1$), early condition-by-stage interaction (I1; teal, adjusted $p < 0.05$), interaction coefficient ($\Delta\Delta$) and adjusted p (q). Colours show each gene's expression relative to its own mean across all samples; they do not rank genes by fold change (S1 log2FC column). **(B)** Expression trajectories (biological replicates and condition means) of the three group-16012 genes and of the three most induced group-7843 genes. **(C) Approximate positions** in the chromosome-level *C. dipterum* assembly (GCF_949628265.1), from the best BLASTP match of each gene model; the open symbol marks LOC135945372, a fourth group-16012 gene annotated only in the newer assembly, 18 kb upstream of the CD12318 locus; it has no expression data because the RNA-seq reads were counted against the original annotation, in which it is absent. Group-7843 genes form tandem clusters on chromosomes 1 and 2, with two further loci on chromosome 4, whereas group-16012 genes are dispersed on chromosomes X and 3. (D) Pairwise global amino-acid identity among the four *C. dipterum* group-16012 genes (CD06903 represented by the Mth-like protein of the chromosome-level assembly, because the original model is fused with a neighbouring gene; asterisk, LOC135945372, the fourth copy shown in C), three group-7843 genes, *D. melanogaster* Mth and Mthl10, and the five *Neocloeon triangulifer* (Nt) Mth-like proteins closest to group 16012. Label colours: magenta, group 16012; grey, group 7843; black, *D. melanogaster*; blue, *N. triangulifer*.

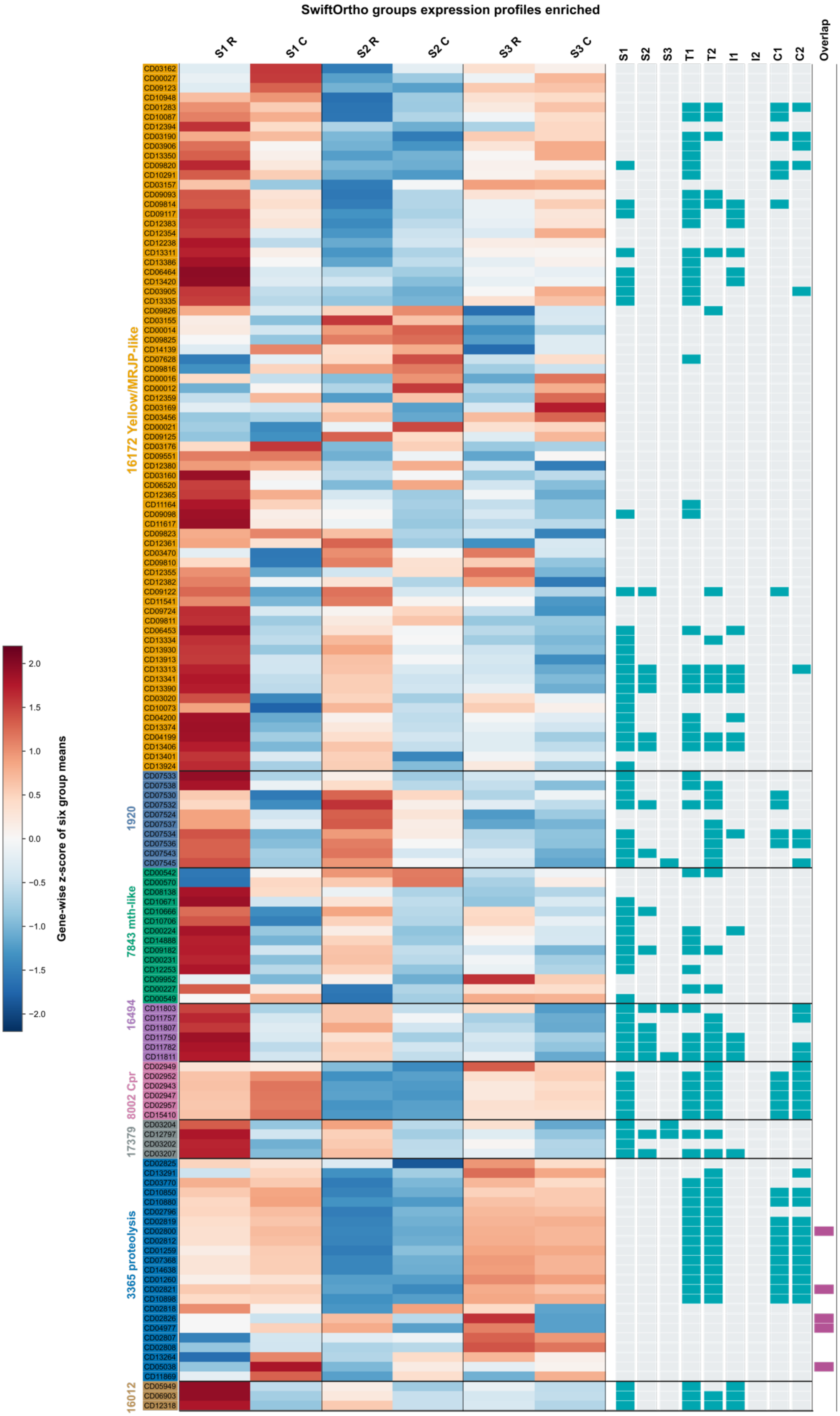


SwiftOrtho groups expression profiles enriched
S1 R
S1 C
S2 R
S2 C
S3 R
S3 C
S1
S2
S3
T1
T2
I1
I2
C1
C2
Overlap
16172 Yellow/MRJP-like
CD03162
CD00027
CD09123
CD10948
CD01283
CD10087
CD12394
CD03190
CD03906
CD13350
CD09820
CD10291
CD03157
CD09093
CD09814
CD09117
CD12383
CD12354
CD12238
CD13311
CD13386
CD06464
CD13420
CD03905
CD13335
CD09826
CD03155
CD00014
CD09825
CD14139
CD07628
CD09816
CD00016
CD00012
CD12359
CD03169
CD03456
CD00021
CD09125
CD03176
CD09551
CD12380
CD03160
CD06520
CD12365
CD11164
CD09098
CD11617
CD09823
CD12361
CD03470
CD09810
CD12355
CD12382
CD09122
CD11541
CD09724
CD09811
CD06453
CD13334
CD13930
CD13913
CD13313
CD13341
CD13390
CD03020
CD10073
CD04200
CD13374
CD04199
CD13406
CD13401
CD13924
1920
CD07533
CD07538
CD07530
CD07532
CD07524
CD07537
CD07534
CD07536
CD07543
CD07545
7843 mth-like
CD00542
CD00570
CD08138
CD10671
CD10666
CD10706
CD00224
CD14888
CD09182
CD00231
CD12253
CD09952
CD00227
CD00549
16494
CD11803
CD11757
CD11807
CD11750
CD11782
CD11811
8002 Cpr
CD02949
CD02952
CD02943
CD02947
CD02957
CD15410
17379
CD03204
CD12797
CD03202
CD03207
3365 proteolysis
CD02825
CD13291
CD03770
CD10850
CD10880
CD02796
CD02819
CD02800
CD02812
CD01259
CD07368
CD14638
CD01260
CD02821
CD10898
CD02818
CD02826
CD04977
CD02807
CD02808
CD13264
CD05038
CD11869
16012
CD05949
CD06903
CD12318
Gene-wise z-score of six group means
2.0
1.5
1.0
0.5
0.0
−0.5
−1.0
−1.5
−2.0

**Supplementary Figure 8. Expression profiles of the eight SwiftOrtho groups enriched in at least one comparison.** The heatmap shows 139 RNA-seq-tested members of groups 16172, 1920, 7843, 16494, 8002, 17379, 3365 and 16012. The six expression columns show condition-stage means of $\log_2(\text{normalized count} + 1)$, centered and scaled within each gene. Significance strips mark stage-specific differential expression (S1-S3), temporal changes within regenerating gills (T1-T2), condition-by-stage interactions (I1-I2), and temporal changes within controls (C1-C2). A magenta strip marks six group-3365 models occurring in three pairs of overlapping annotated intervals in the original assembly; whether each model represents an independent locus remains unresolved. Group names are provisional functional descriptions**.**

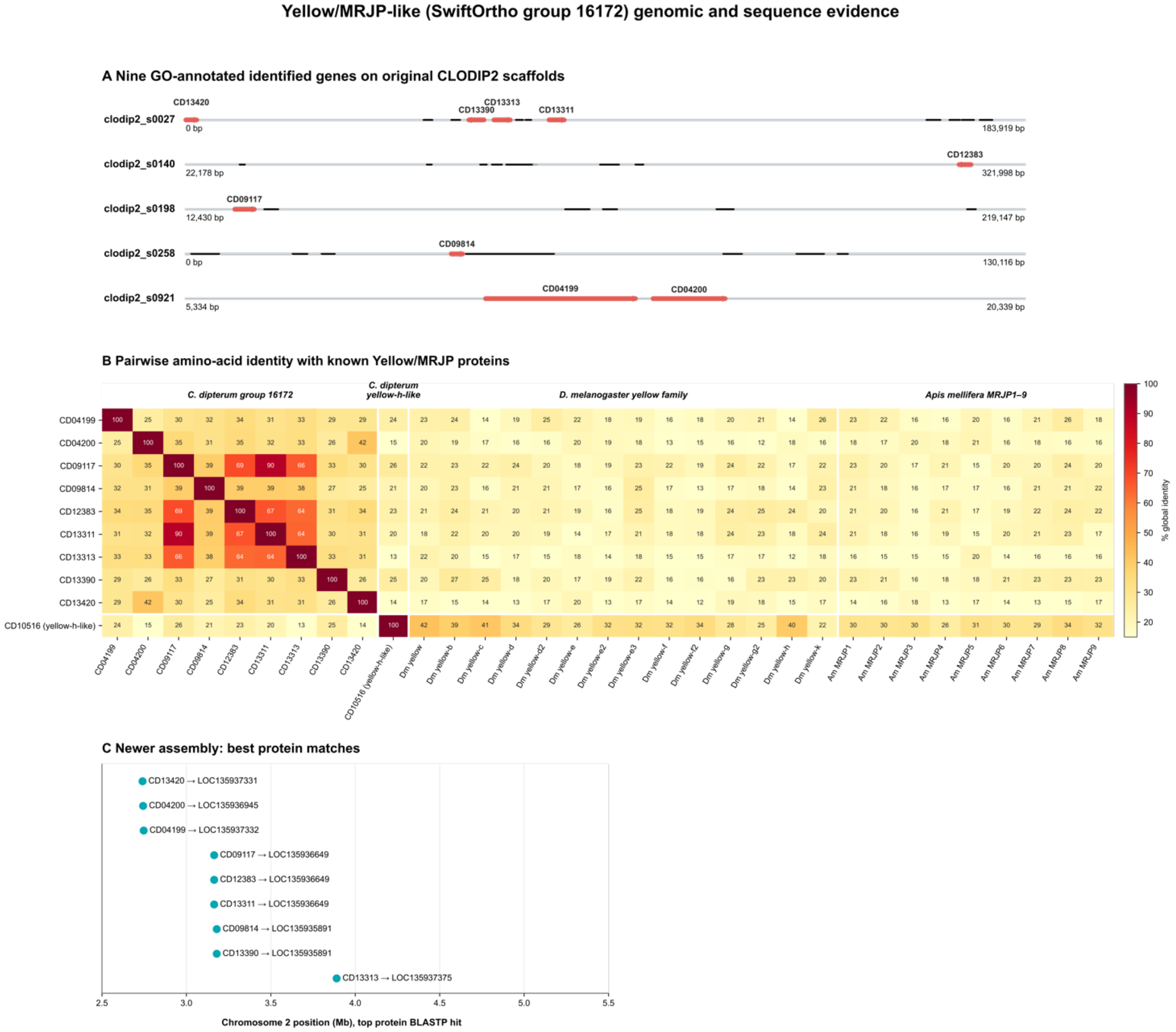


**Supplementary Figure 9. Genomic and sequence evidence for nine Yellow/MRJP-like family (group-16172) gene models associated with the strongest ProtT5 GO enrichments. (A)** Original CLODIP2 scaffold intervals and orientations of nine gene models contributing to the strongest ProtT5 enrichments for peptidyl-tyrosine autophosphorylation and positive regulation of axon regeneration. **Coral** marks these nine early-interaction genes; black segments mark other genes assigned to the same SwiftOrtho group 16172 in the displayed scaffold regions. Black does not indicate an absence of GO predictions: these models did not contribute to the two highlighted enrichments, but some carry the same predicted terms or other annotations. Bar lengths represent annotated genomic gene spans, which may include introns, rather than protein lengths; arrowheads point right for the positive strand and left for the negative strand. The pale gray horizontal line is the coordinate ruler for a local region of each scaffold, not the entire scaffold. Each scaffold has its own coordinate scale, so apparent bar lengths should not be compared across scaffold rows without reference to their base-pair coordinates. **(B)** Global pairwise amino-acid identity (%) of one representative protein per gene model for the nine group-16172 proteins and the *C. dipterum* yellow-h-like protein CD10516 (canonical yellow; a different SwiftOrtho group), against each other, the 14 *D. melanogaster* yellow-family proteins and the nine *Apis mellifera* major royal jelly proteins (MRJP1–9; UniProt). Group-16172 proteins share 25–90% identity with one another but at most 27% with any known Yellow or MRJP protein, whereas CD10516 shares 40–42% with *D. melanogaster yellow*, yellow-c and yellow-h, consistent with group 16172 being a divergent, possibly lineage-specific branch of the

Yellow/MRJP family. Identity = identical / aligned residues of a global alignment (Biopython PairwiseAligner; match 2, mismatch −1, gap opening −8, extension −1). (C) **Best** protein BLASTP matches on the newer chromosome-level assembly. The nine old models have **only six distinct best-hit LOC identifiers**; protein and flanking-nucleotide anchors disagree for some models. These observations do not establish one-to-one orthology, a complete duplication history or 80 independent paralogs. The ProtT5 kinase- and axon-related GO assignments are predictions, not experimentally validated functions; the corresponding BP enrichment is lost when these nine proteins are excluded.

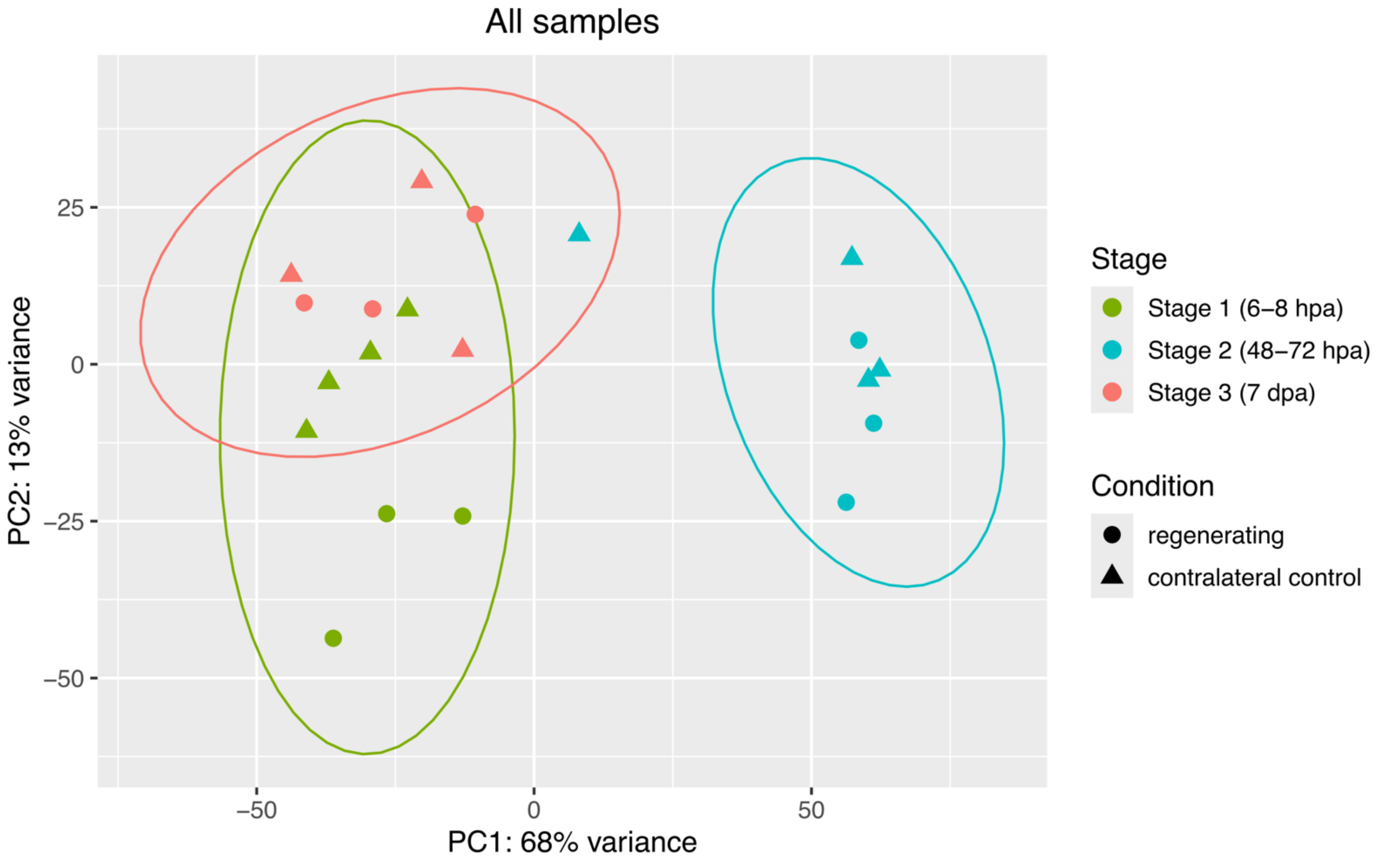


**Supplementary Figure 10.** Principal Component Analysis (PCA) of all samples from regeneration Stages 1, 2, and 3. PCA was performed to reduce transcriptomic data dimensionality and evaluate sample clustering between regenerating and contralateral control gills across stages. Samples cluster according to both regeneration stage and experimental condition, indicating clear transcriptional differences between groups and supporting the statistical robustness and reproducibility of the dataset. PC1 explains 68% of the variance, whereas PC2 explains 13% of the variance. Ellipses represent the dispersion of samples within each stage.

### Supplementary Note 1. Comparison of the annotation methods with UniProt annotations

This note gives the full comparison summarised in Results ('Protein language models increase annotation coverage'). Reference numbers refer to the main-text reference list.

Here, we used the *C. dipterum* UniProt reference proteome [15] (UP000494165; UniProt release 2024_01) that comprises 16,287 genes encoding 30,339 protein sequences (29,640 non-fragments). 6,443 genes (39.6%) had at least one Gene Ontology (GO) [16, 17] annotation (Supplementary Data 2). These reference annotations are the GO terms of *D. melanogaster* UniProt entries transferred to their *C. dipterum* reciprocal-best-hit orthologs (hereafter, the UniProt *D. melanogaster* ortholog annotation; see Methods). Coverage was 5,780 genes for Biological Process (BP), 5,240 for Molecular Function (MF), and 5,988 for Cellular Component (CC) (Table 1). UniProt's own GO annotation of the *C. dipterum* proteins covered 9,934 genes in July 2023, when the predictions were made, and the current release (updated July 2026) assigns GO terms to 10,733 genes (BP 6,813; MF 8,377; CC 8,577); all of these annotations are electronically inferred (evidence code IEA) by automatic pipelines such as TreeGrafter, ARBA, InterPro2GO and UniRule. We used the genes first annotated by UniProt after July 2023 as an independent test of the predictions .

Out of the 16,287 reference genes, 6,443 have at least one term from the UniProt *D. melanogaster* ortholog-based annotation in any GO aspect. Among the remaining 9,844 genes, the homology-based aggregate mapping provides a BP annotation for 34.7% and an MF annotation for 38.1%, whereas ProtT5 provides predictions for 97.4% and 79.5%, respectively. Coverage depends on the GO aspect: DeepGO+, for example, covers 98.8% in CC but only 10.5% in MF. SeqVec covered slightly more genes than ProtT5 across all three aspects, showing that coverage alone cannot determine which method to prioritize, without considering other aspects such as recovery or informativeness (see below). Together, they support an aspect-specific strategy that retains HO assignments and uses language-model predictions to address remaining gaps.

#### Recovery of UniProt GO annotations by different methods

Because *C. dipterum* lacks extensive experimentally validated functional annotations, we assessed the agreement between the predictions generated by each method and existing UniProt GO annotations. This analysis was performed at the gene level, using the GO annotations that UniProt assigned to *C. dipterum* proteins in July 2023 (9,934 genes) as the reference (Supplementary Fig. 1A,B). To account for the hierarchical structure of GO, we applied an ontology-based comparison scheme [12], classifying predictions according to their relationship with the UniProt reference terms as hit (exact match), close (direct parent or child), related (within the same ontology branch), or unrelated (outside the corresponding branch) (Supplementary Fig. 1D).

Annotation coverage and concordance with UniProt references varied considerably among methods (Supplementary Fig. 1D,E). HMMER exhibited the highest proportion of exact and close matches, but annotated a relatively small fraction of proteins, indicating strong agreement with existing annotations at the expense of coverage.

Among methods with wide coverage, agreement with the UniProt annotations depended on the GO aspect (Supplementary Fig. 1D,E). For BP, 32% of DeepGO, 34% of DeepGO+, 38% of UniProt *D. melanogaster* ortholog, 31% of ProtT5 and 25% of SeqVec predictions matched the reference term or a term in its branch (exact matches: 16%, 11% and 8% for the UniProt *D. melanogaster* ortholog-based annotation, ProtT5 and SeqVec, against 5% and 2% for DeepGO and DeepGO+); for MF and CC, ProtT5 reached 61% and 60%, compared with 52% and 49% for DeepGO. For BP, most predictions from the deep learning predictors (DeepGO, DeepGO+) and from the protein language models (ProtT5, SeqVec) fell outside the ontology branch of the reference term, and branch-level agreement was lowest for the language models. For MF and CC, ProtT5 and SeqVec reached branch-level agreement comparable to or higher than that of the other deep learning predictors, whereas orthology- and HMMER-based transfers showed the highest agreement but annotated far fewer proteins. Because the *C. dipterum* UniProt annotations are themselves electronic transfers, this comparison measures concordance with existing annotations rather than prediction accuracy.

Most Dme-orth BP predictions identified as unrelated were developmental and physiological processes characterised genetically in *D. melanogaster*, such as oogenesis, wing morphogenesis or determination of adult lifespan, which domain-based electronic annotation does not assign. At the gene level, 94% of the genes annotated by Dme-orth and 89% of those annotated by ProtT5 had at least one BP prediction in the same branch as a UniProt term (Supplementary Data 1 (Table 1.7)). Together with coverage and specificity (see below), this analysis motivated a hierarchical strategy to expand the proteome’s annotations, in which HO annotations, which agree best with UniProt, are used first and ProtT5 predictions fill the remaining gaps.

To test the predictions against annotations the pLM and DL methods could not have used, we took advantage of later UniProt releases. Of the 6,365 genes without any UniProt GO annotation in July 2023, when the predictions were made, 1,635 have since received GO annotations in at least one aspect (BP 776 genes; MF 851; CC 1,243). For those that the HO mapping could not annotate (BP 164; MF 225; CC 303), ProtT5 made predictions for 156, 196 and 264 genes; among these, it had predicted the exact term later assigned by UniProt for 22%, 28% and 41% of genes (BP, MF and CC, respectively), and a term in the same ontology branch for 35%, 51% and 61%, compared with 2%, 5% and 22% (exact term) and 12%, 10% and 35% (same branch) when the same predictions were shuffled among genes (Supplementary Data 1 (Table 1.4)). SeqVec performed slightly below ProtT5 (exact term for 20%, 17% and 36% of the genes it annotated), whereas DeepGO and DeepGO+ performed close to the shuffled expectation, reflecting very general predicted terms. Where HO annotations existed, they agreed most closely with the new UniProt terms (exact term for 76-81% of the genes with an HO annotation), as expected because both draw on related sources (for example, TreeGrafter and InterPro). Because the new UniProt annotations are themselves electronic, this test again measures agreement with independent later annotation rather than experimental accuracy.

#### Specificity of predicted GO annotations

To further characterize the functional information provided by each method, we examined the information content (IC) of the predicted GO terms. IC reflects features of the terms as related to the overall graph in which they are embedded. Usually they reflect the specificity of an annotation within the ontology, with higher values generally corresponding to more detailed, described terms (specific) and located deeper in the corresponding ontology graph (the higher the distance to the root, the more informative). ProtT5 and SeqVec produced the annotations with the highest median IC in all three aspects (Supplementary Fig. 1C; in BP, tied with the UniProt *D. melanogaster* ortholog-based annotation), suggesting that their predictions tend to provide a greater level of functional detail. In contrast, DeepGO and DeepGO+ exhibited lower IC values, reflecting a tendency to assign broader, less specific GO terms.

ProtT5 increased direct assignments to several representative terms. For example, “SCF-dependent proteasomal ubiquitin-dependent protein catabolic process” increased from 7 to 235 genes (0.07% to 2.39% of the 9,844), “signal transduction” from 49 to 343 (0.50% to 3.48%), and “proteolysis” from 443 to 597 (4.50% to 6.06%). Six of the 13 representative terms that first appear when ProtT5 is added (black outlines in Fig. 3B) are labelled in the figure: “axon regeneration” (96 genes), “negative regulation of endopeptidase activity” (87), “transport of virus in host, cell to cell” (62), “peptidyl-tyrosine phosphorylation” (57), “inflammatory response” (52), and “positive regulation of kinase activity” (51). The axon-regeneration and kinase-regulation predictions share 32 genes, so they do not represent independent gene groups. Among the genes with these terms assigned, 11 genes with the axon-regeneration label and ten with the kinase-regulation label had significant early condition-by-stage interactions (see below); the corresponding counts were three for endopeptidase regulation, one for peptidyl-tyrosine phosphorylation, and none for the inflammatory-response or virus-transport labels.

### Supplementary Note 2. Agreement between homology-based and ProtT5 annotation and enrichment

ProtT5 transfers the GO terms of the closest reference protein in embedding space, so its terms need not coincide with those transferred by homology, and its predictions tend to be more specific (Supplementary Fig. 1C). We therefore compared the two annotations at two levels, using the final parent-pruned assignments: the homology-based (HO) set, the union of the UniProt D. melanogaster ortholog-based, SwiftOrtho, OrthoFinder and HMMER transfers, and the ProtT5 set alone. For each HO term, the ProtT5 terms were classified as in Supplementary Fig. 1 (exact; close, a direct parent or child; related, another ancestor or descendant; unrelated), and the best Wang semantic similarity, which depends only on the GO graph and not on annotation frequencies, was recorded.

Gene by gene, across all genes with both annotations, the ProtT5 terms matched the HO terms far more often than when the ProtT5 term sets were shuffled among genes (Supplementary Table 1). In BP, 36% of the HO terms were predicted exactly by ProtT5 and 50% had a ProtT5 term in the same branch, against 3% after shuffling; the mean best Wang similarity was 0.57, against 0.17.

We then repeated the BP enrichment of the regeneration gene sets on the same 8,726 DESeq2-tested genes with both annotations, once with their HO terms and once with their ProtT5 terms, with the same topGO weight01 test. Of the ten HO terms with FDR $< 0.05$, ProtT5 recovered eight exactly (G protein-coupled receptor and neuropeptide signaling, protein dephosphorylation in two gene sets, leading strand elongation, chitin-based cuticle development and two histidine catabolism terms) and one as a closely related term (negative regulation of endopeptidase activity for negative regulation of cysteine-type endopeptidase activity). Considering all terms with nominal $p < 0.01$, the HO and ProtT5 term sets were semantically closer than random ProtT5-tested term sets of the same size in all eight gene sets tested (best-match Wang similarity above the 95th percentile of 200 random draws), and a median of about two-thirds of the genes behind the HO terms also contributed to ProtT5 terms.

Finally, in the 4,879 tested genes without an HO BP annotation, ProtT5 terms yielded 38 terms with FDR $< 0.05$. For each, we determined the share of its significant genes that belong to a single SwiftOrtho APC group. The kinase- and axon-related terms of the stage 1, early temporal and early interaction sets derived mostly (52-90%) from the Yellow/MRJP-like group, as described in the main text; two small terms (three and nine genes) were also concentrated in single groups. In contrast, the tracheal, cuticle and chorion, Toll and innate immune, neural and Wnt signaling terms of the temporal sets, and neuropeptide signaling at stage 1, were each supported by genes from many groups (largest group $\leq$ 15%).

Thus, ProtT5 annotation agrees with homology-based annotation well above chance and, on the same genes, reproduces the homology-based enrichments, mostly as identical terms, while adding further, often more specific terms. Enrichments that ProtT5 provides for genes without homology annotation can rest on a single expanded family, as for the Yellow/MRJP-like group, and were therefore checked for family concentration. Code and full results: analysis/t5_vs_ho_concordance/.

| Aspect | Genes with HO and ProtT5 | Exact (%) | Same branch (%) | Same branch, shuffled (%) | Best Wang similarity, observed / shuffled |
|---|---|---|---|---|---|
| BP | 9,294 | 35.8 | 49.6 | 3.4 | 0.57 / 0.17 |
| MF | 8,666 | 47.6 | 58.8 | 6.3 | 0.66 / 0.19 |
| CC | 8,437 | 35.3 | 54.8 | 18.3 | 0.64 / 0.36 |

Supplementary Table 1. Gene-by-gene agreement between homology-based (HO) and ProtT5 terms. For each HO term of a gene, the gene's ProtT5 terms were classified as exact or as in the same GO branch (exact, parent/child or other ancestor/descendant); shuffled, ProtT5 term sets randomly reassigned among the same genes. Wang similarity, mean over HO terms of the highest similarity to any ProtT5 term of the gene.

### Supplementary Note 3. Functional themes of the early wound response and of the temporal transitions

This note gives the candidate genes behind the functional themes summarised in Results. Reference numbers refer to the main-text reference list.

The “innate immunity” and “melanisation” include enriched annotations that highlighted pathways associated with melanin production, immune recognition and proteolytic regulation. Both HO and ProtT5 associated yellow-like (CD10516) with melanin biosynthesis and ple-like (CD16261) with dopamine biosynthesis. ProtT5 additionally associated a prophenoloxidase-like candidate (CD13380) with melanin biosynthesis, extending the set of candidate genes linked to the synthesis of melanin that is deposited in insects during wound healing. The immune-related annotations also included components associated with Toll signaling, peptidoglycan recognition and serpin-mediated protease regulation. In particular, ProtT5 recovered melanization defense and peptidoglycan recognition signaling terms for candidates whose HO-based annotations were predominantly associated with proteolysis or broader stimulus responses. Together, these findings identify candidate molecular components potentially involved in coordinating melanization and innate immune responses following amputation. In the cell signaling and growth regulation theme, enriched terms revealed candidate components of receptor-mediated signaling. Both annotation approaches associated Torso-like (CD09979) and Drk-like (CD01732) with positive regulation of the MAPK cascade, while Ptp4E/Ptp10D-like receptor tyrosine phosphatases (CD02327 and CD01720) were linked to protein dephosphorylation. ProtT5 further associated InR-like (CD04122) and Lnk-like (CD05341) with receptor tyrosine kinase signaling, complementing their HO-based MAPK-related annotations. These associations suggest the involvement of conserved signaling components potentially connecting injury responses to subsequent growth and tissue regeneration. The cellular stress and proteolysis included annotations related to protein turnover, stress responses and signaling regulation. Cullin-domain candidates (CD00610 and CD03123) were associated with proteolysis, suggesting potential roles in ubiquitin-mediated protein turnover. This transcriptional signal had been detected in the previous study of *C. dipterum* gill regeneration [10]. Additional candidates included Lic-like (CD10495), Puc-like (CD11583) and Sesn-like (CD02356), for which ProtT5 provided annotations associated with kinase regulation, protein dephosphorylation and starvation response, respectively. These findings extend the functional interpretation of genes associated with general stimulus responses toward more defined signaling and metabolic stress-related processes, including the JNK and mTOR pathways [20, 21]. Finally, in the cell-state regulation and tissue remodeling theme, enriched annotations highlighted processes associated with differentiation, cytoskeletal organization, adhesion and extracellular matrix remodelling. HO-based annotations identified differentiation-associated candidates, including lozenge-like (CD12425), Argos-like (CD00578) and kon-like (CD02594), while ProtT5 associated these genes with receptor tyrosine kinase signaling. Both approaches recovered proteolysis and collagen catabolic processes for metalloprotease candidates, including Mmp1-like (CD08713). A solid link between EGFR/MAPK, integrins, extracellular matrix and epithelial integrity has been established in *D. melanogaster* [22, 23]. These results identify candidate processes potentially involved in epithelial reorganization and tissue remodeling during the early response to amputation.

Beyond extending the four functional themes identified through homology-based annotations, GO enrichment suggested two additional processes associated with the early transcriptional response: chromatin organization and RNA-mediated regulation, and lipid turnover and homeostasis (Supplementary Fig. 5). Chromatin organization was recovered with all three annotation sets (nucleosome, cellular component: FDR $< 0.05$ with the homology-based and integrated annotations; related BP terms at nominal $p < 0.01$), whereas the lipid-related terms appeared only with ProtT5 (nominal $p < 0.01$; exploratory; Supplementary Data 4). For chromatin organisation, ProtT5 recovered enriched terms associated with nucleosome assembly, transcriptional regulation and RNA-mediated gene silencing. These included Dicer-2-like candidates (CD15089 and CD12953), Argonaute-like proteins (CD00834 and CD06864), and Mov10-like CD05901, associated with regulatory non-coding RNA-mediated processes [24, 25]. Nucleosome assembly annotations were supported by multiple histone genes, including H1, H2A, H2B, H3 and H4, with both homology-based and ProtT5 annotation. Together, these associations suggest that chromatin organization and post-transcriptional regulation may contribute to the early response to injury, potentially accompanying the changes in cellular state required during regeneration. However, the enrichment results do not establish the direction of chromatin remodeling or changes in transcriptional activity. Previous studies in *D. melanogaster* have demonstrated a role for epigenetic regulation during regeneration [26, 27] which support our findings. Evidence for RNA processing in other systems is weaker. Regarding lipid turnover and homeostasis, ProtT5 additionally recovered terms associated with monoacylglycerol biosynthesis, phosphatidylglycerol catabolism and triglyceride homeostasis. These annotations included PLA2-domain candidates (CD07132 and CD14451) and a DAGAT-annotated candidate (CD06902), suggesting potential involvement of lipid synthesis and degradation. Additional candidates containing lipase, α/β-hydrolase and lipoxygenase-related domains provided complementary evidence for lipid metabolism, although they were associated with other enriched processes. These findings identify lipid homeostasis as an additional functional theme potentially relevant to the early injury response, without establishing the underlying metabolic changes.

To describe the functional annotations of genes changing as regeneration progresses, we examined GO enrichment between consecutive stages within regenerating gills using HO, ProtT5 (T5) and integrated (AGG) annotations (Supplementary Data 4). This analysis provides context for transcriptional changes within regenerating tissue. Section 3.5 then tests which temporal changes differ significantly from those in intact controls.

During the transition from wound healing to active regeneration (stage 1 to-stage 2), all three annotation sets recovered leading strand elongation. Contributing genes included candidates annotated as DNA polymerase alpha (CD07750) and, with ProtT5, Cdc6 (CD02611), consistent with a representation of DNA replication functions among the changing genes. ProtT5 and AGG also recovered tracheal development and morphogenesis terms. These included several Osiris-like candidates, such as CD12307 (Osi1-like) and CD15801 (Osi15-like), suggesting possible links to tissue architecture during gill regeneration, as Osiris genes are involved in protein secretion through the ER and cuticle deposition [28]. These enrichments identify candidate functions but do not by themselves demonstrate increased cell proliferation or tracheal growth or remodeling.

During the transition from active regeneration to recovery (stage 2 to-stage 3), tracheal terms remained enriched with ProtT5 and AGG. Their contributing genes included Osi18-like CD11769 and CD11019, which have Breathless/Heartless-like annotations. This transition is characterized by the regrowth of the gill tracheal arbor and these additional annotations identify genes with potential roles in this process. ProtT5 also recovered DNA unwinding involved in DNA replication, including Mcm6-like CD08176. Both the ProtT5 and the integrated (AGG) annotation sets recovered motor neuron axon guidance; with the integrated set, its genes included Osi24-like CD16344. The biological meaning of this neuronal GO prediction in regenerating gills remains uncertain. Together, these results show how the choice of annotation source changes the functions suggested by the temporal gene sets; the interaction analysis below addresses which expression trajectories are distinct from controls.

### Supplementary Note 4. Gene-family enrichment with OrthoFinder orthogroups

The gene-family scan (Fig. 5A; Supplementary Data 5) groups C. dipterum genes by SwiftOrtho APC clustering, which keeps homologous families together, including lineage-specific expansions. To test whether the results depend on this choice, we repeated the scan with the OrthoFinder orthogroups used for annotation transfer. OrthoFinder inferred 32,687 orthogroups across the 21 proteomes; 8,210 contained C. dipterum genes (14,527 genes; 1,293 orthogroups with only C. dipterum genes), and 1,565 C. dipterum genes remained unassigned. With unassigned genes treated as single-gene groups, 9,091 groups contained at least one of the 13,894 DESeq2-tested genes, compared with 8,097 APC groups. SwiftOrtho grouping is more conservative: 4,241 C. dipterum genes (of 16,092 with a gene identifier in the proteome) are in no APC group, against 1,565 left unassigned by OrthoFinder, so the APC scan covers 10,487 of the tested genes and the OrthoFinder scan 13,724; ungrouped genes remain in the background of both scans. The universe, the seven comparisons, the gene-level significance criteria, the one-sided hypergeometric test and the BH correction within each comparison were identical to the APC scan.

OrthoFinder divided several APC groups into smaller orthogroups: the Yellow/MRJP-like group (16172) into eight, mostly C. dipterum-only, orthogroups, and the conserved Methuselah-like group (7843) into six. Despite this, 10 of the 12 enriched APC group-comparisons, in seven of the eight groups, had an orthogroup containing their significant genes at FDR $< 0.05$ (Supplementary Table 2). The early-interaction and stage-1 enrichments of the Yellow/MRJP-like family were retained in its two largest orthogroups (10/31 genes, adjusted $p = 2.3 \times 10^{-7}$; 19/57 genes, adjusted $p = 1.3 \times 10^{-5}$). The mayfly-specific Methuselah-like group 16012 corresponds exactly to one C. dipterum-only orthogroup (3/3 genes, adjusted $p = 0.012$). In group 7843, all nine stage-1 genes belong to five C. dipterum-only orthogroups (best: 5/6 genes, adjusted $p = 0.011$); its two genes in the orthogroup shared with the D. melanogaster Methuselah receptors were not differentially expressed at stage 1. The two late-temporal enrichments (groups 3365 and 8002) were not retained, because their significant genes were distributed over several smaller orthogroups.

The finer orthogroups also identified enrichments not detected at the APC level: serpins (stages 1 and 2), protein-tyrosine phosphatases (early interaction and stage 1), S1/CLIP serine proteases (stage 1) and sulfotransferases (late transition). These agree with the endopeptidase-regulation, protein-dephosphorylation and melanisation themes identified by GO enrichment and pathway mapping (Supplementary Figs. 3 and 4). Thus, the lineage-restricted Yellow/MRJP-like and Methuselah-like responses do not depend on the grouping method; the finer orthogroup partition loses power for families spread over several orthogroups and resolves some additional, smaller groups. Full results are in Supplementary Data 5 (sheets 5c and 5d).

| APC group | Comparison | APC: significant/tested (adj. p) | Orthogroups spanned | Best orthogroup: significant/tested (adj. p) |
| --- | --- | --- | --- | --- |
| 16172 Yellow/MRJP-like | Early interaction | 13/73 ($7.9 \times 10^{-7}$) | 8 | 10/31 ($2.3 \times 10^{-7}$) |
| 16172 Yellow/MRJP-like | Stage 1 | 24/73 ($3.5 \times 10^{-7}$) | 8 | 19/57 ($1.3 \times 10^{-5}$) |
| 16012 Methuselah-like (mayfly) | Early interaction | 3/3 (0.016) | 1 | 3/3 (0.012) |
| 7843 Methuselah-like (conserved) | Stage 1 | 9/14 ($1.3 \times 10^{-4}$) | 6 | 5/6 (0.011) |
| 1920 | Stage 1 | 8/10 ($7.8 \times 10^{-5}$) | 1 | 9/11 ($1.3 \times 10^{-5}$) |

| | | | | |
|---|---|---|---|---|
| 1920 | Late temporal | 8/10 (0.029) | 1 | 9/11 (0.013) |
| 16494 | Stage 1 | 6/6 ($2.1 \times 10^{-4}$) | 1 | 6/6 ($2.4 \times 10^{-4}$) |
| 16494 | Stage 2 | 5/6 ($1.9 \times 10^{-5}$) | 1 | 5/6 ($2.1 \times 10^{-5}$) |
| 17379 | Stage 1 | 4/4 (0.030) | 1 | 4/4 (0.020) |
| 8002 | Stage 1 | 5/6 (0.014) | 2 | 5/5 (0.0028) |
| 8002 | Late temporal | 6/6 (0.029) | 2 | 5/5 (0.22) |
| 3365 | Late temporal | 14/23 (0.0043) | 5 | 9/17 (0.49) |

Supplementary Table 2. Enriched APC group-comparisons (Fig. 5A) and the best OrthoFinder orthogroup containing their significant genes, with the same test and correction. Adjusted p, BH-adjusted within each comparison.

#### Supplementary Note 5. Comparison with the previous gill-regeneration dataset

This note gives the full comparison summarised in Results ('The early wound response requires early sampling'). Reference numbers refer to the main-text reference list.

To identify which responses were reproducible and which were specific to the early phase sampled here, we re-analysed the raw reads of a previous transcriptomic study of *C. dipterum* gill regeneration [10] with the same pipeline and thresholds used here (Methods). It should be noted that this experiment differed in several respects: whole gills were removed at their base rather than the distal half; regenerating and contralateral gills were sampled after the first (2-3 dpa) and second moults (approximately 4-5 dpa), so no wound-healing stage was included (Supplementary Data 7). Responses after the first days were reproducible. Half of the genes differentially expressed at our stage 2 (88 of 172 genes tested in both datasets) were also differentially expressed at 2-3 dpa, 85 of them in the same direction (odds ratio 3.6; $p = 6 \times 10^{-16}$), and all 23 stage 3 genes shared with the 4-5 dpa set changed in the same direction. Induction of a PDGF/VEGF receptor-like gene (Pvr-like CD15505) and a PDGF/VEGF-like ligand (CD04403) was observed in both datasets, and three gene families enriched among our stage 1 up-regulated genes (groups 1920, 16494 and 17379) were also enriched in the previous dataset, mostly among up-regulated genes. That study based its GO enrichment on annotations of *D. melanogaster* orthologues only (extracted from Biomart); with a comparable ortholog-based annotation (UniProt *D. melanogaster* ortholog-based), only 1,223 of the 2,808 genes differentially expressed at 2-3 dpa in our re-analysis (44%) carry GO terms, compared with 2,069 with the homology-based and 2,797 with the integrated annotation. The main functional themes reported for early regenerating gills in that study [10], up-regulation of cell cycle, nucleosome assembly, ribosome biogenesis and proteostasis genes and down-regulation of ion transport and sensory genes, were recovered relative to contralateral controls with our annotations. The cell cycle, nucleosome assembly, ion transport and sensory signals were also enriched among differentially expressed genes that lacked a UniProt *D. melanogaster* ortholog-based annotation, and were therefore supported independently of the annotation used originally. Enrichment of protein neddylation, which involves few genes, was not significant with the integrated annotation; the role of this pathway rests mainly on the pharmacological evidence of that study [10].

However, other responses were specific to the early phase of wound healing sampled here. Overlap with our stage 1 was lower (251 of 810 genes; 70% in the same direction). The JNK targets puc-like and Mmp1-like, the Fos (kayak)-like gene, the NF-κB pathway genes Relish and cactus, the insulin receptor and ImpL2, the mayfly-specific Methuselah-like receptors (group 16012; Supplementary Fig. 7), and the Yellow/MRJP-like family were up-regulated at stage 1 but not at either time point of the previous study, where Mmp1-like was instead down-regulated. The Yellow/MRJP-like group was not enriched in the previous dataset under any of the thresholds tested, and its few differentially expressed members were mostly down-regulated (Supplementary Data 7). Conversely, Wnt (wingless and Wnt2) genes, cubitus interruptus-like and Dpp genes changed after whole-gill removal but not in our experiment. Neither ribosome biogenesis, protein folding, proteasome and neddylation terms were enriched in any of our comparisons. DNA replication and mitotic cell cycle genes increased between stages 1 and 2 within our regenerating gills but were not enriched relative to contralateral controls. Unlike ours, the contralateral controls of the previous experiment barely changed between its two time points (one differentially expressed gene), and more than half of its temporal changes in regenerating gills (888 of 1,617 genes) were also significant condition-by-time interactions, compared with 210 of 2,398 for our stage 1-to-2 transition. As in our data, ProtT5 annotated nearly all genes differentially expressed in the previous dataset, including 1,573 of the 1,585 genes at 2-3 dpa that lacked a UniProt *D. melanogaster* ortholog-based annotation, compared with 846 for the homology-based mapping. Thus, later regeneration-associated changes, corresponding with the regeneration and termination phases, were reproducible across both experiments, whereas the wound-healing response, Yellow/MRJP-like family and the Methuselah-like receptors, is revealed only in our study by early sampling.

### Descriptions of Supplementary Data files

**Supplementary Data 1.** Master supplementary table. Datasets, differential expression, annotation coverage and orthology species.

Sheets: 1.1_RNAseq_samples, 1.2_DE_counts_coverage, 1.3_genes_GO_by_method, 1.4_UniProt_temporal_test, 1.5_signalling_pathways, 1.6_species_orthology, 1.7_S1_gene_level_agreement.

**Supplementary Data 2.** GO term predictions generated by the annotation methods.

Sheets: UniProt_BP, UniProt_MF, UniProt_CC, HO_BP, HO_MF, HO_CC, AGG_BP, AGG_MF, AGG_CC, T5_BP, T5_MF, T5_CC, SwiftOrtho_BP, SwiftOrtho_MF, SwiftOrtho_CC, OrthoFinder_BP, OrthoFinder_MF, OrthoFinder_CC.

**Supplementary Data 3.** Source data for Figure 3 (Biological Process annotations contributed by homology and ProtT5 beyond UniProt).

Sheets: Legend, 3a_48_representative_terms, 3b_13_B_only_terms, 3c_77_eligible_terms, 3d_plot_source_data, 3e_six_terms_gene_evidence, 3f_six_terms_DE_summary, 3g_six_terms_overlap.

**Supplementary Data 4.** GO enrichment of the stage-specific, temporal and condition-by-stage interaction gene sets, by annotation source and ontology.

Sheets: Legend, Index, BP, MF, CC.

**Supplementary Data 5.** One-sided over-representation of significant genes in SwiftOrtho APC groups (gene families) across seven comparisons (8,097 groups; 56,679 tests).

Sheets: Legend, 5a_significant_FDR05, 5b_all_8097_groups, 5c_OrthoFinder_vs_APC, 5d_OrthoFinder_FDR05.

**Supplementary Data 6.** Gene-level evidence (DESeq2 results, transferred annotation, old- and new-assembly coordinates) for all 150 members of the eight families enriched in at least one comparison (Supplementary Data 5).

Sheets: Legend, 6_gene_evidence.

**Supplementary Data 7.** Comparison with the re-analysed gill-regeneration dataset of Martín-Blanco et al. 2024 (BioProject PRJNA1077402).

Sheets: Legend, design_comparison, DE_overlap, family_tests, yellow_sensitivity, annotation_coverage, interaction_summary, theme_tests, themes_without_fly_ortholog.

#### Data and code availability

Raw RNA-seq reads: European Nucleotide Archive, project PRJEB69285. The gene count matrix and sample metadata, the DESeq2 results, the per-method gene–GO annotation files (raw, identifier-resolved and final parent-pruned, with the mappings used for enrichment), the orthology groups, the protein sequences used and the reprocessed counts of dataset PRJNA1077402: Zenodo, https://doi.org/10.5281/zenodo.25016610 (CC BY 4.0). Analysis code, with instructions to reproduce all results: https://github.com/CBBIO/cloeonreg (MIT licence).
